# Sensitivity of Gait Variables to Sex-Specific Pelvis and Lower Limb Geometries in Musculoskeletal Models

**DOI:** 10.64898/2026.12.11.771086

**Authors:** Sheeba Davis, Russell T. Johnson, Matthew C. O’Neill, Brian R. Umberger

## Abstract

Musculoskeletal modeling and simulation are widely used to study human locomotion. However, the musculoskeletal geometries in most models are derived from adult male specimens and are used to study both females and males without accounting for sex-specific anatomy. Very few female-specific models exist, and none are currently suitable for use as a standard gait model. Therefore, we developed a female-specific musculoskeletal model by replacing the pelvis and lower limb skeletal elements in a commonly used model with female geometries, and correspondingly adjusted the joint functions and muscle attachments. We investigated the effects of sex-specific skeletal geometry (female versus male) and scaling approach (uniform versus non-uniform) on patterns and magnitudes of gait variables in females. We used an existing dataset comprising three-dimensional motion capture and ground reaction force data from five healthy adult females walking overground at an average speed of 1.30 m/s. Kinematics, joint moments, hip muscle forces, and hip joint contact force were evaluated for each participant using uniform and non-uniformly scaled female- and male-specific models. All gait variables displayed similar waveform patterns with little differences in magnitude between scaling approaches. In contrast, magnitude differences were found for certain variables between the sex-specific models, with the female-specific model producing greater hip joint moments, hip muscle forces, and hip joint contact force than the male-specific model. These findings underscore the importance of incorporating sex-specific musculoskeletal geometry to understand sex differences in human gait.

## 1 INTRODUCTION

Musculoskeletal modeling and simulation are widely used to study the mechanics and energetics of locomotion.^1,2^ Musculoskeletal models are used to quantify variables such as joint kinematics and joint moments, and other quantities that are difficult to measure directly, such as muscle forces and joint contact forces. However, model outputs are sensitive to the assumptions underlying them. Among the many aspects of biomechanical modeling, musculoskeletal geometry is an important factor that affects joint center and muscle attachment locations.^3,4^ Musculoskeletal models are typically developed by creating three-dimensional (3-D) skeletal geometries from anatomical data acquired via medical imaging devices. Most human musculoskeletal models are derived from adult male specimens^5–20^ and are commonly used to study both females and males, potentially overlooking important sex differences. Therefore, musculoskeletal models based on female anatomical data are needed to better understand how sex-specific differences affect common biomechanical variables in gait studies.

Musculoskeletal models developed so far were predominantly based on the musculoskeletal geometry of adult male specimens.^5–20^ There are very few peer-reviewed papers describing female-specific models that are freely accessible. For example, some of the 3-D pelvis and/or lower limb skeletal geometries based on female anatomical data are publicly accessible,^21,22^ but some are not.^3,23,24^ However, none of the currently available peer-reviewed models are available for use as a standard gait model in the commonly used OpenSim^25^ or AnyBody^18^ modeling software. In other cases, generic models based on male anatomy have been scaled to match the anthropometry of female subjects (e.g.,^26–29^). However, it is unclear to what extent gait analysis results obtained for female subjects are affected by using generic musculoskeletal models that are based on male anatomical data.

Generic musculoskeletal models do not account for sex differences in musculoskeletal geometry, which may be particularly relevant for the pelvis segment. The pelvis is the skeletal element with the most pronounced sex-specific differences within the skeletal anatomy,^30^ likely affecting muscle function and joint loading. Generally, females have a relatively wider pelvis than males.^31–33^ Some of the other differences that are commonly observed in a female pelvis compared to a male pelvis are: laterally extending iliac blades, wider sciatic notch, larger bi-ischial breadth, and a longer pubis with a wider sub-pubic angle.^31,32,34^ The variations between female and male pelves could affect the locations of the hip joint centers and muscle attachments on the pelvis.^3,35^ Recent studies have shown that using subject-specific models derived from MRI data^3,36^ or selecting a lower limb model from an anatomical database^37,38^ that closely matches the anthropometry of a specific subject leads to accurate estimation of joint contact forces. However, creating such detailed subject-specific models or MRI-based anatomical datasets is both time-consuming and technologically demanding. Hence, we sought to assess the impact of incorporating female-specific pelvis and lower limb geometries in a generic musculoskeletal model on gait variables for female subjects.

Generic musculoskeletal models are typically scaled linearly^39^ to represent the size of a specific subject. Linear scaling is performed either uniformly or non-uniformly using the ratio of segment dimensions for a subject and a generic model.^39^ In uniform scaling, the same scale factors are used for all three dimensions for each segment. In non-uniform scaling, distinct scale factors are used for the antero-posterior, medio-lateral, and supero-inferior dimensions. The non-uniform approach may be particularly relevant for the pelvis, having been shown to produce more accurate scaling of the pelvis segment than the uniform approach, likely due to the human pelvis not scaling isometrically.^40,41^ In addition, the prediction of hip joint reaction forces was shown to be more accurate with non-uniform scaling of the pelvis than with uniform scaling in orthopedic patients.^42^ It is possible that scaling a generic male pelvis non-uniformly might adequately capture the salient feature of the female pelvis in musculoskeletal models, making the availability of sex-specific models less important, but this is presently unknown. Understanding the impact of the generic model that is used and the scaling approach is critical to enhance the utility of musculoskeletal modeling in biomechanical analysis.

Therefore, the objective of this study was to investigate the effects of using musculoskeletal models with female- and male-specific pelvis and lower limb geometries on gait variables in females. The specific gait variables investigated in this study were pelvis and lower limb kinematics, joint moments, hip muscle forces, and hip joint contact force. We assessed the similarity in waveform patterns and differences in the magnitude of the variables of interest when using musculoskeletal models with female- and male-specific pelvis and lower limb geometries. We also evaluated whether the waveform patterns and the magnitude of variables of interest are affected when employing uniform versus non-uniform scaling approaches.

## 2 METHODS

### 2.1 Musculoskeletal models

A 3-D musculoskeletal model^16,17^ (14 rigid body segments, 37 degrees of freedom, and 80 muscle actuators) based on an adult male specimen^43^ was used and is referred to as male-specific. A female-specific model was created by replacing the pelvis, femur, patella, tibia, and fibula skeletal geometries in the male-specific model with female skeletal geometries.^21^ The available female right hemipelvis and right lower-limb skeletal geometries^21^ were translated and rotated in MeshLab^44^ to align their positions and orientations with the corresponding segment reference frames in the male model. The transformed right-side geometries were then mirrored across the sagittal plane to create the corresponding left-side geometries. The original male lower limb joint definitions were adjusted to align with the female skeletal geometries. The source for the female skeletal elements^21^ did not include the torso, upper limb, or sacrum, and the foot geometries were distorted and incomplete. Thus, we retained the male torso, upper limb, sacrum and foot in the female-specific model. The female^21^ and male^17^ individuals whose bones were scanned had similar overall body dimensions, and the talus and calcaneus sizes were consistent, making it unnecessary to scale the male sacrum and foot bones to fit the male model. However, the ankle joint definition in the female model had to be adjusted to align the male foot bones with the distal morphology of the female tibia and fibula. Muscle attachments and wrap cylinders in the female-specific model were adjusted from their locations in the male-specific model to align with the female skeletal geometries using the OpenSim Creator software.^45^ In adjusting muscle attachments from the original male model, we moved the attachments to the same anatomical locations on the female skeletal elements to maintain consistency between the female and male models. For each muscle, optimal fiber length and tendon slack length were scaled by the ratio of muscle–tendon length in the female model to that in the male model, with both models positioned in the same default position. Thus, the models are sex-specific in terms of musculoskeletal geometry, whereas muscle architecture parameters are based on a mixed sex dataset.^46^ The female-specific model developed in this study is freely available on the SimTK website (https://simtk.org/projects/femalemodel) so other scientists can use it in their own research.

### 2.2 Secondary data

An existing dataset^47^ was used for analysis that consists of 3-D optical motion capture data for five healthy female adults (age: 28±1 yrs, height: 1.63±0.04 m, mass: 61±8 kg, lower limb length: 0.86±0.03) who walked overground across three flush-mounted force platforms at a target speed of 1.3 m/s speed (actual speed: 1.3±0.15 m/s). The data consists of a static calibration trial and three walking trials per participant, consisting of ground reaction forces and marker coordinates of retro-reflective markers placed on the pelvis and lower limb segments. The marker coordinates and ground reaction forces were extracted from the static calibration trial and the walking trials to compatible file formats and were imported to OpenSim 4.5 software^25^ for analysis. Further details on data collection and preprocessing may be found in the original publication.^47^

### 2.3 Model scaling conditions

Female- and male-specific musculoskeletal models were linearly scaled using both uniform and non-uniform approaches to match the size of each participant. In the uniform scaling approach, the same scale factor was applied across all three dimensions for each body segment. Conversely, the non-uniform scaling approach used distinct scale factors across the three dimensions for the pelvis segment, while the remaining body segments were scaled uniformly. A marker set was defined on both models that corresponded to the experimental markers in the dataset.^47^ The scale factor for the uniform scaling approach was derived from the distance ratios between experimental and corresponding virtual markers. Specifically for the pelvis, a set of distances were measured and averaged between the following sets of markers: anterior superior iliac spine (ASIS) and posterior superior iliac spine (PSIS) markers; left and right ASIS markers and PSIS markers; iliac crest and greater trochanter markers. The marker pairs were: (1) right ASIS and right PSIS, (2) left ASIS and left PSIS, (3) right and left ASIS, (4) right and left PSIS, (5) right iliac crest and right greater trochanter, and (6) left iliac crest and left greater trochanter. In the non-uniform scaling approach, distinct scale factors were used for the antero-posterior (distance between ASIS and PSIS), medio-lateral (distance between left and right ASIS and PSIS), and supero-inferior (distance between the iliac crest and greater trochanter) dimensions of the pelvis segment. The scaling tool in OpenSim^25^ was used to scale both female- and male-specific models to match subject anthropometry based on the static calibration trial. Thus, four scaled models were generated for each participant, representing the following conditions: uniform scaling female-specific model, non-uniform scaling female-specific model, uniform scaling male-specific model, and non-uniform scaling male-specific model. Maximum isometric force for each muscle in the scaled models was updated using muscle-volume estimates obtained from height- and mass-based regression equations derived from imaging data.^48^

### 2.4 Biomechanical data analysis

The four scaled models were used to compute 3-D joint kinematics and moments, hip muscle forces, and hip joint contact force. 3-D joint kinematics were calculated over the full gait cycle for each walking trial using the inverse kinematics algorithm in OpenSim.^49^ The inverse kinematics algorithm uses least-squares optimization to minimize the differences between virtual markers on the model and experimental markers on the subjects.^50^ The 3-D joint kinematics and ground reaction force data were used to calculate net joint moments using an inverse dynamics approach.^50^ Muscle forces were estimated using a static optimization approach with a minimum squared muscle activation criterion.^51–53^ Hip joint contact force was computed from the estimated hip muscle forces and external ground reaction forces.^54^

### 2.5 Gait variables and statistical analysis

The kinematic variables that were analyzed are: pelvic rotation (the angle of rotation of the pelvis about the vertical axis), pelvic tilt (the angle of rotation about the medio-lateral axis of the pelvis), pelvic list (the angle of rotation of the antero-posterior axis of the pelvis), hip flexion-extension, hip abduction-adduction, and hip internal-external rotation angles, knee flexion-extension angle, ankle dorsi-plantar flexion angle, and subtalar inversion-eversion angle. The net joint moment variables are: hip flexion-extension, hip abduction-adduction and hip internal-external moments, knee flexion-extension moment, ankle dorsi-plantar flexion moment, and subtalar inversion-eversion moment. To simplify the analyses, individual hip muscles in the model were grouped based on their primary functional roles as defined by the signs and magnitudes of their moment arms about the hip joint axes. From this, six hip muscle groups were defined consisting of the hip flexors, extensors, abductors, adductors, internal rotators, and external rotators. Hip joint contact forces were reported in the pelvis frame to represent the hip loads acting on the acetabulum. To account for differences in body size among the subjects, some analyses were performed with dimensionless variables.^55^ Joint moments were scaled by body weight and lower limb length, and hip joint contact force was scaled by body weight. Scaled joint moments were multiplied by 100 and expressed as percentages to yield similar magnitudes as the scaled forces. Data series were time-normalized across the gait cycle (0 - 100%), averaged across trials within each subject, and then averaged across subjects for each of the four conditions.

Similarities in waveform patterns and differences in the magnitudes of output variables across the four conditions were assessed using zero-lag cross-correlation (*r*) and root-mean-square deviation (RMSD), respectively. A value of *r* closer to positive 1 indicates that the shapes of two waveforms are more similar, and an RMSD value closer to 0 indicates that the magnitudes of two waveforms are more similar. Sex-specific effects on the output variables were assessed by comparing *r* and RMSD values between female- and male-specific models. Similarly, the effects of scaling approaches on the output variables were assessed by comparing the *r* and RMSD values between uniform and non-uniform scaling conditions. Differences in the peak values of hip joint contact forces were tested between sex-specific models and also between scaling approaches using a two-way repeated measures ANOVA. Additionally, paired t-tests were conducted on the peak values to compare female- and male-specific model conditions within each scaling approach, as well as to compare between uniform and non-uniform scaling conditions within each sex-specific model.

### 2.6 Muscle moment arms and peak isometric joint moments

Sex differences between the female- and male-specific models for muscle moment arms and peak isometric joint moments were compared with experimental data from the literature. To facilitate these comparisons, the female- and male-specific models were non-uniformly scaled to representative sex-specific population average adult heights^56^ and a common absolute pelvis width of 17.5 cm, defined as the distance between the hip joint centers. The common absolute pelvis width specified for the population average scaled models was based on published data indicating comparable values in adult females and males.^57–60^ Body masses of 75 kg for the male-specific model and 65 kg for the female-specific model were selected to approximate the global mean adult body mass indices.^61^ Maximum isometric muscle forces in the population average scaled models were updated using muscle volumes estimated from the height- and mass-based regression equations derived from imaging data.^48^ The moment arm analysis focused on specific hip muscles for which sex-specific experimental data have been reported, including gluteus maximus, hamstrings, adductor magnus, and gluteus medius.^62,63^ Peak isometric joint moments of population average scaled models were scaled by body mass and height, and compared with published experimental data^64,65^ across the corresponding joint ranges of motion for hip flexion and extension, hip abduction and adduction, hip internal and external rotation, knee flexion and extension, ankle dorsiflexion and plantar flexion, and subtalar inversion and eversion.

## 3 RESULTS

Results for each of the dependent variables are presented for the four specific model conditions: uniform scaling of the female-specific model (UF), non-uniform scaling of the female-specific model (NUF), uniform scaling of the male-specific model (UM), and non-uniform scaling of the male-specific model (NUM). In each subsection below, results are presented based on these sex-specific models and scaling conditions. The overall effect of sex-specific model was presented by averaging across scaling conditions (female: UF and NUF; male: UM and NUM). The overall effect of the scaling approach was presented by averaging across sex-specific model conditions (uniform: UF and UM; non-uniform: NUF and NUM). Female- and male-specific model conditions were also compared separately within each scaling approach, and uniform and non-uniform scaling approaches were compared separately within each sex-specific model condition.

### 3.1 Kinematics

Overall, we observed similarities in the kinematic patterns across the four conditions (Figure 1). These similarities were evaluated by averaging the cross-correlation coefficients across kinematic variables, which exceeded 0.96 for all comparisons (Table 1). Cross-correlation coefficients for the individual variables are reported in Table S1. Separate plots of the group mean kinematic variables and corresponding standard deviations for each of the four conditions are presented in Section S2 of the Supporting Information. In contrast to the tight correspondence in movement patterns, there were differences in magnitude for some kinematic variables, as assessed by RMSD. When averaged across variables, the RMSD was slightly greater between sex-specific models (1.13°) than between scaling approaches (0.60°) (Table 2). This result held true when sex-specific model results were compared within each scaling approach, and when scaling approach results were compared within each sex-specific model (Table 2). While several sex-specific differences in magnitude were evident (Figure 1), the kinematic variables with the greatest RMSD values were hip rotation (3.13°), ankle angle (2.77°) and subtalar joint angle (3.59°) (Table S1).

**Figure 1.**
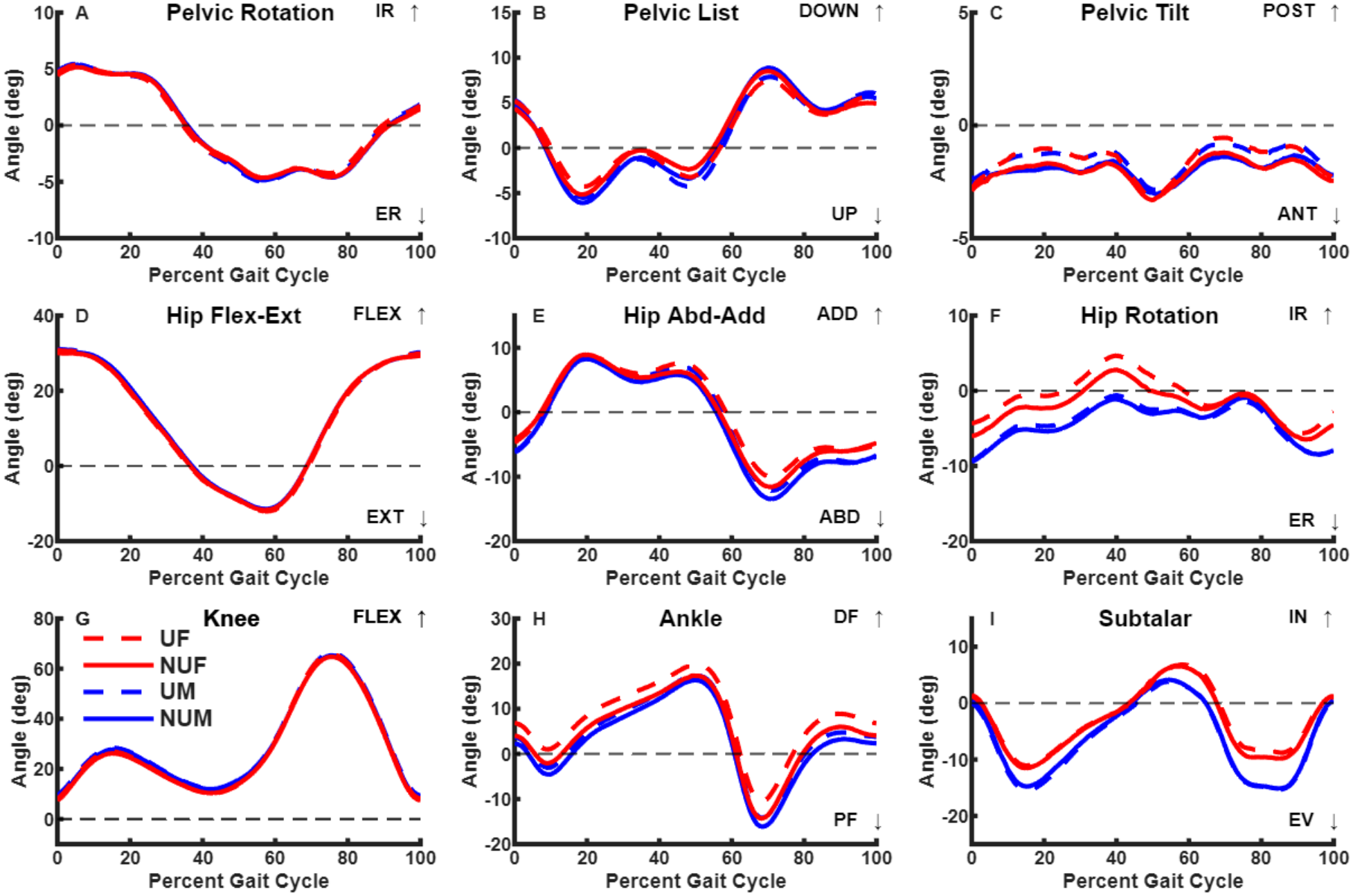
Group mean global pelvis angles (A-C) and lower limb joint angles for the hip (D-F), knee (G), and ankle complex (H-I) for each of the four conditions. The conditions were UF: uniform scaling female-specific model, NUF: non-uniform scaling female-specific model, UM: uniform scaling male-specific model, and NUM: non-uniform scaling male-specific model. The kinematic patterns were similar across conditions for all variables. For certain variables, there were greater differences in magnitude between sex-specific models than for the scaling approach. IR: internal rotation, ER: external rotation, ANT: anterior, POST: posterior, FLEX: flexion, EXT: extension, ADD: adduction, ABD: abduction, DF: dorsiflexion, PF: plantar flexion, IN: inversion, and EV: eversion. All lower limb variables are reported for the right side.

**Table 1.** Mean cross-correlation coefficients (r) for kinematics, joint moments (normalized to body weight & lower limb length and expressed in percentage), hip muscle forces, and hip joint contact force (normalized to body weight) across the model (female- and male-specific) and scaling (uniform and non-uniform) conditions.

|  | **Cross-correlation coefficient** |  |  |  |
| Conditions | Kinematics | Joint Moments (%BWxLL) | Hip Muscle Forces | Hip Joint Contact Force (BW) |
|---|---|---|---|---|
| Uniform Female & Uniform Male | 0.958 | 0.995 | 0.975 | 0.996 |
| Non-uniform Female & Non-uniform Male | 0.983 | 0.992 | 0.979 | 0.997 |
| Female & Male | 0.973 | 0.994 | 0.977 | 0.997 |
| Uniform Female & Non-uniform Female | 0.984 | 0.999 | 0.998 | 0.999 |
| Uniform Male & Non-uniform Male | 0.996 | 0.999 | 0.998 | 0.999 |
| Uniform & Non-uniform | 0.993 | 0.999 | 0.999 | 0.999 |

Note: BW = body weight, LL = lower limb length. All lower limb variables are reported for the right side.

**Table 2.** Mean root mean square deviation (RMSD) for kinematics, joint moments (normalized to body weight & lower limb length and expressed in percentage), hip muscle forces, and hip joint contact force (normalized to body weight) across the model (female- and male-specific) and scaling (uniform and non-uniform) conditions.

|  | **Root mean square deviation** |  |  |  |
| Conditions | Kinematics (deg) | Joint Moments (%BWxLL) | Hip Muscle Forces (N) | Hip Joint Contact Force (BW) |
|---|---|---|---|---|
| Uniform Female vs Uniform Male | 1.29 | 0.47 | 86.3 | 0.461 |
| Non-uniform Female vs Non-uniform Male | 0.98 | 0.46 | 82.4 | 0.421 |
| Female vs Male | 1.13 | 0.46 | 84.1 | 0.441 |
| Uniform Female vs Non-uniform Female | 0.74 | 0.20 | 27.6 | 0.151 |
| Uniform Male vs Non-uniform Male | 0.49 | 0.16 | 19.9 | 0.113 |
| Uniform vs Non-uniform | 0.60 | 0.18 | 22.8 | 0.129 |

Note: deg = degree, BW = body weight, LL = lower limb length, N = newton. All lower limb variables are reported for the right side.

### 3.2 Joint moments

As with the kinematic variables, there were similarities in the joint moment patterns across the four conditions (Figure 2). The averaged cross-correlation coefficients across variables for all comparisons exceeded 0.99 (Table 1), with the coefficients for each variable listed in Table S2. Separate plots of the group mean joint moments and corresponding standard deviations for each of the four conditions are presented in Section S3 of the Supporting Information. The differences in magnitude, as assessed by RMSD, were greater between sex-specific models (0.46 %BW×LL) than between scaling approaches (0.18 %BW×LL) (Table 2). This result held true when sex-specific model results were compared within each scaling approach, and when scaling approach results were compared within each sex-specific model (Table 2). As with the kinematics variables, several sex-specific differences in magnitude were evident (Figure 2), with the greatest RMSD values observed in hip adduction-abduction (1.08 %BW×LL), and subtalar joint moments (0.61 %BW×LL) (Table S2).

**Figure 2.**
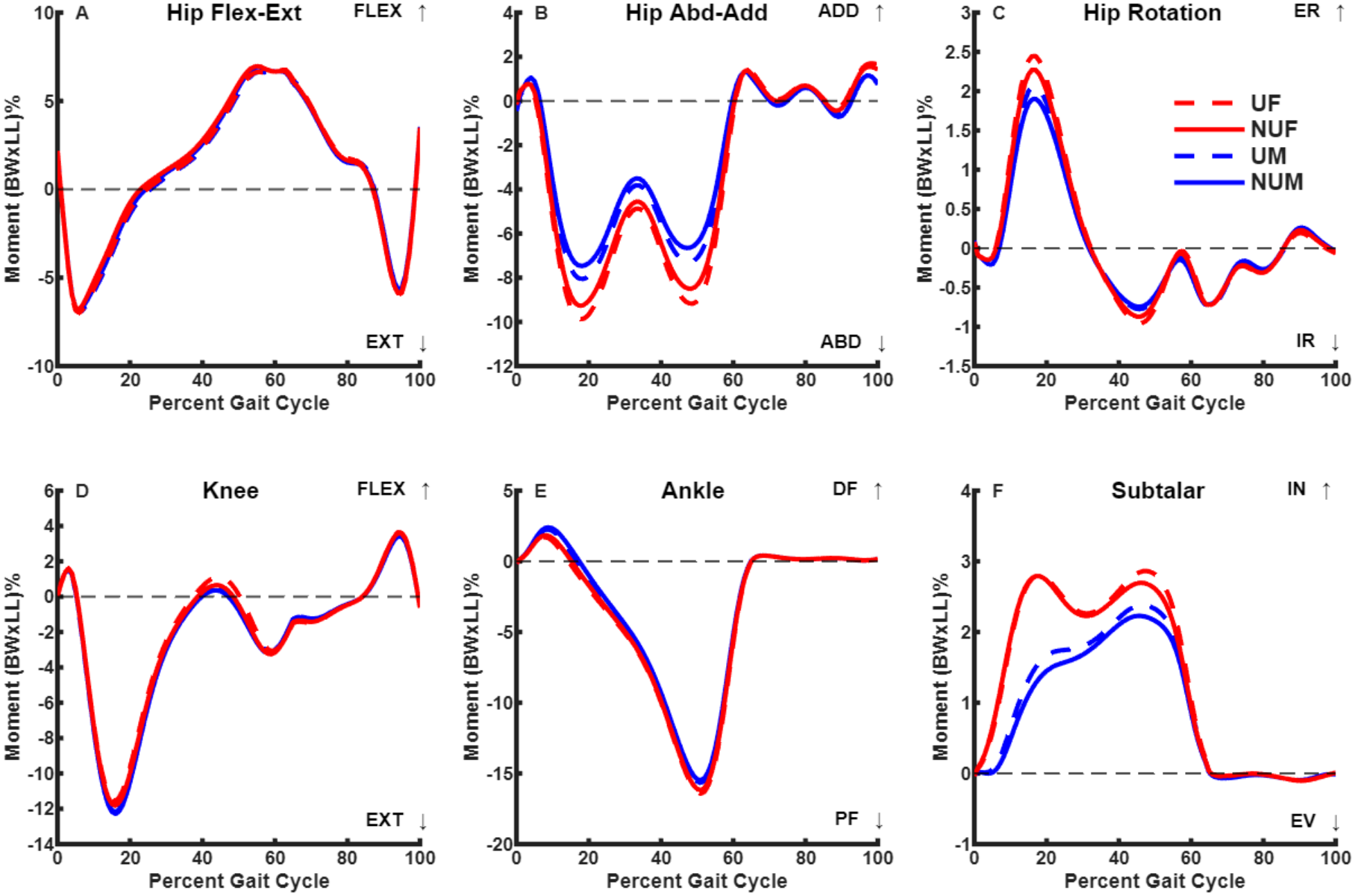
Group mean joint moments (normalized to body weight and limb length, and expressed as a percentage) for the hip (A-C), knee (D), and ankle complex (E & F) for each of the four conditions. The conditions were UF: uniform scaling female-specific model, NUF: non-uniform scaling female-specific model, UM: uniform scaling male-specific model, and NUM: non-uniform scaling male-specific model. The kinetic patterns were similar across conditions for all variables. For certain variables, there were greater differences in magnitude between sex-specific models than for the scaling approach. FLEX: flexion, EXT: extension, ADD: adduction, ABD: abduction, IR: internal rotation, ER: external rotation, DF: dorsiflexion, PF: plantar flexion, IN: inversion, and EV: eversion. All variables are reported for the right side.

### 3.3 Muscle forces

Similar to the kinematics and joint moments, we observed consistent patterns in hip muscle forces across the four conditions (Figure 3). The cross-correlation coefficients averaged across hip muscle force variables exceeded 0.97 for all comparisons (Table 1), and the coefficients for individual variables are included in Table S3. Separate plots of the group mean muscle force variables and corresponding standard deviations for each of the four conditions are presented in Section S4 of the Supporting Information. In contrast to the tight correspondence in hip muscle force patterns, there were differences in magnitude for some muscle force variables, as assessed by RMSD. When averaged across variables, the RMSD was greater between sex-specific models (84.1 N) than between scaling approaches (22.8 N) (Table 2). This result held true when sex-specific model results were compared within each scaling approach, and also when scaling approach results were compared within each sex-specific model (Table 2). While the sex-specific differences in magnitude were evident for all muscle force variables, the variables with the greatest RMSD values were hip internal rotator (123.4 N) and flexor muscle forces (176.0 N) (Table S3).

**Figure 3.**
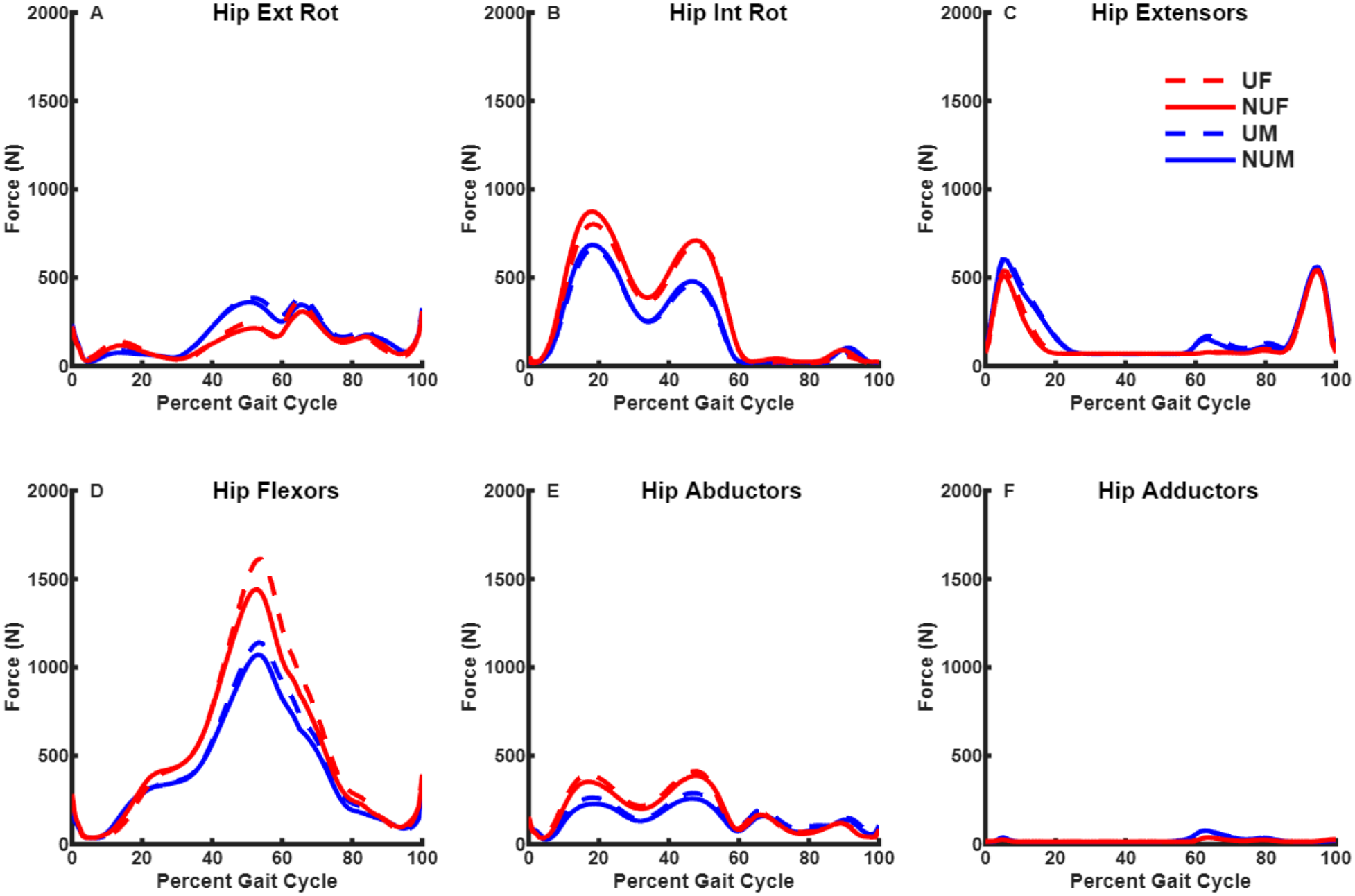
Group mean muscle forces for the hip external & internal rotators (A & B), extensors & flexors (C & D), and abductors & adductors (E & F) for each of the four conditions. The conditions were UF: uniform scaling female-specific model, NUF: non-uniform scaling female-specific model, UM: uniform scaling male-specific model, and NUM: non-uniform scaling male-specific model. The muscle force patterns were similar across conditions for all variables. For all muscle force variables, there were greater differences in magnitude between sex-specific models than for the scaling approach. All variables are reported for the right side.

### 3.4 Joint contact force

Consistent with the other variables, there were similarities in the hip joint contact force patterns across the four conditions (Figure 4). Separate plots of the group mean hip joint contact force and corresponding standard deviations for each of the four conditions are presented in Section S5 of the Supporting Information. The averaged cross-correlation coefficients exceeded 0.99 for all comparisons (Table 1). In contrast to the tight correspondence in joint contact force patterns, there were differences in magnitude, as assessed by RMSD. As with the muscle forces, RMSD for the hip joint contact force, when normalized to body weight, was greater between sex-specific models (0.44 BW) than between scaling approaches (0.13 BW) (Table 2). This result held true when sex-specific model results were compared within each scaling approach, and also when scaling approach results were compared within each sex-specific model (Table 2). There was a significant main effect of sex-specific models on the peak hip joint contact force normalized to body weight, with the female-specific model exhibiting a greater peak force than the male-specific model [F(1,4) = 203.67, p = 1.40×10^−4^]. In contrast, there was no significant effect of the scaling approach on the peak hip joint force [F(1,4) = 2.17, p = 0.215]. Additionally, paired t-tests of peak hip joint contact force (Table 3) showed statistically significant differences between uniform scaling female and male conditions and also between non-uniform scaling female and male conditions. However, no significant differences were found between uniform and non-uniform scaling conditions within each sex.

**Figure 4.**
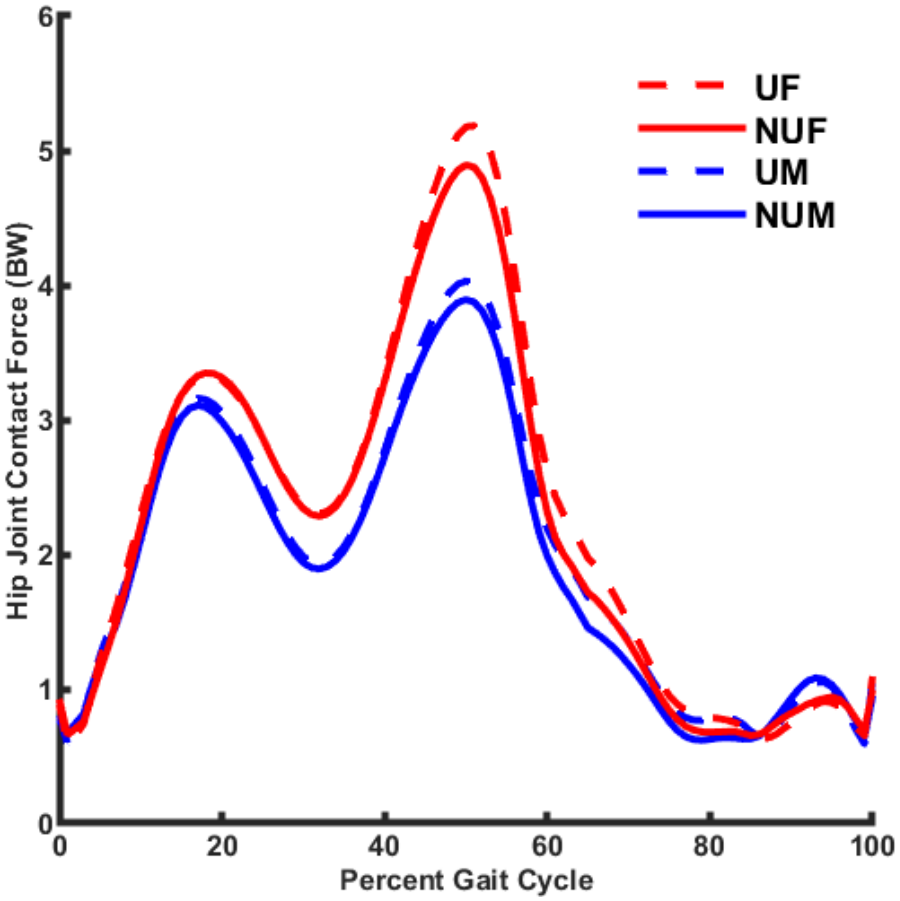
Group mean hip joint contact force (normalized to body weight) for each of the four conditions. The conditions were UF: uniform scaling female-specific model, NUF: non-uniform scaling female-specific model, UM: uniform scaling male-specific model, and NUM: non-uniform scaling male-specific model. The joint contact force patterns were similar across conditions; however, there was a significant difference in magnitude between the sex-specific models compared to the scaling approaches. The female-specific model exhibited a greater peak hip joint contact force than the male-specific model. Hip joint contact force is reported for the right side.

**Table 3.** Paired t-tests performed on the peak values of the group mean right lower limb hip joint contact force (normalized to body weight) across the model (female- and male-specific) and scaling (uniform and non-uniform) conditions. The conditions were UF: uniform scaling female-specific model, NUF: non-uniform scaling female-specific model, UM: uniform scaling male-specific model, and NUM: non-uniform scaling male-specific model.

| **Paired t-test p-values** |  |  |  |  |
| Conditions | UM | NUM | UF | NUF |
|---|---|---|---|---|
| UM | — | 0.330 | 2.11e-05 *** | — |
| NUM |  | — | — | 7.10e-04 *** |
| UF |  |  | — | 0.166 |
| NUF |  |  |  | — |

Note: \* p < 0.05, \*\* p < 0.01, \*\*\* p < 0.001.

### 3.5 Muscle moment arms and peak isometric joint moments

The gluteus medius hip abduction moment arm, and the gluteus maximus and hamstrings hip extension moment arms were, on average, 12%, 9%, and 3% smaller, respectively, in the population average scaled female-specific model than in the population average scaled male-specific model (Figure S14). Published data similarly showed smaller moment arms in females than in males, with differences of approximately 11%,^63^ 7%,^62^ and 13%,^62^ respectively. In contrast, the adductor magnus hip extension moment arm was, on average, 21% larger in the population average scaled female-specific model than in the population average scaled male-specific model. Based on the experimental data reported by Németh and Ohlsén,^62^ the adductor magnus moment arm was, on average, 23% larger in females than in males across 0°–65° of hip flexion. However, the female–male difference decreased with increasing hip flexion, reached zero at 65°, and reversed direction at greater flexion angles. The population average scaled male model was stronger than the population average scaled female model in an absolute sense. However, with peak isometric hip, knee, ankle, and subtalar joint moments normalized to body weight and height, the strength was generally similar between models (Figure S15), which is a common finding in the experimental literature (summarized in^64^ and^65^). The two exceptions were hip extension and hip adduction, where normalized strength was greater in the female model (Figure S15). Further details can be found in the Supporting Information document.

## 4 DISCUSSION

The purpose of this study was to investigate the effects of using musculoskeletal models with female- and male-specific pelvis and lower limb geometries combined with gait data from females on common gait variables. We compared the kinematics, joint moments, muscle forces, and hip joint contact force in females walking at their preferred speeds using sex-specific models that were scaled for body size using uniform and non-uniform scaling approaches. For the different scaling approaches, all output variables displayed similar waveform patterns with little differences in magnitude. In contrast, greater differences in magnitude were noted between sex-specific models, particularly for hip joint moments, hip muscle forces, and hip joint contact force. Notably, the peak hip joint contact force was significantly greater in the female-specific model than in the male-specific model.

In the female-specific model, the greater distance between hip joint centers results in a larger moment arm for the resultant ground reaction force relative to the hip joint (Figure 5A). This anatomical configuration leads to a greater external hip adduction moment during the stance phase compared with the male-specific model. Additionally, the flared ilia in the female-specific model increases the moment arm of the hip abductor muscles (Figure 5B). However, this increased hip abductor muscle moment arm is insufficient to fully counteract the larger hip adduction moment created by the ground reaction force, necessitating greater hip abductor muscle forces than in the male-specific model. Thus, it appears that using the male-specific model with female subjects leads to an underestimate of hip muscle forces, and consequently to hip joint contact forces.

**Figure 5.**
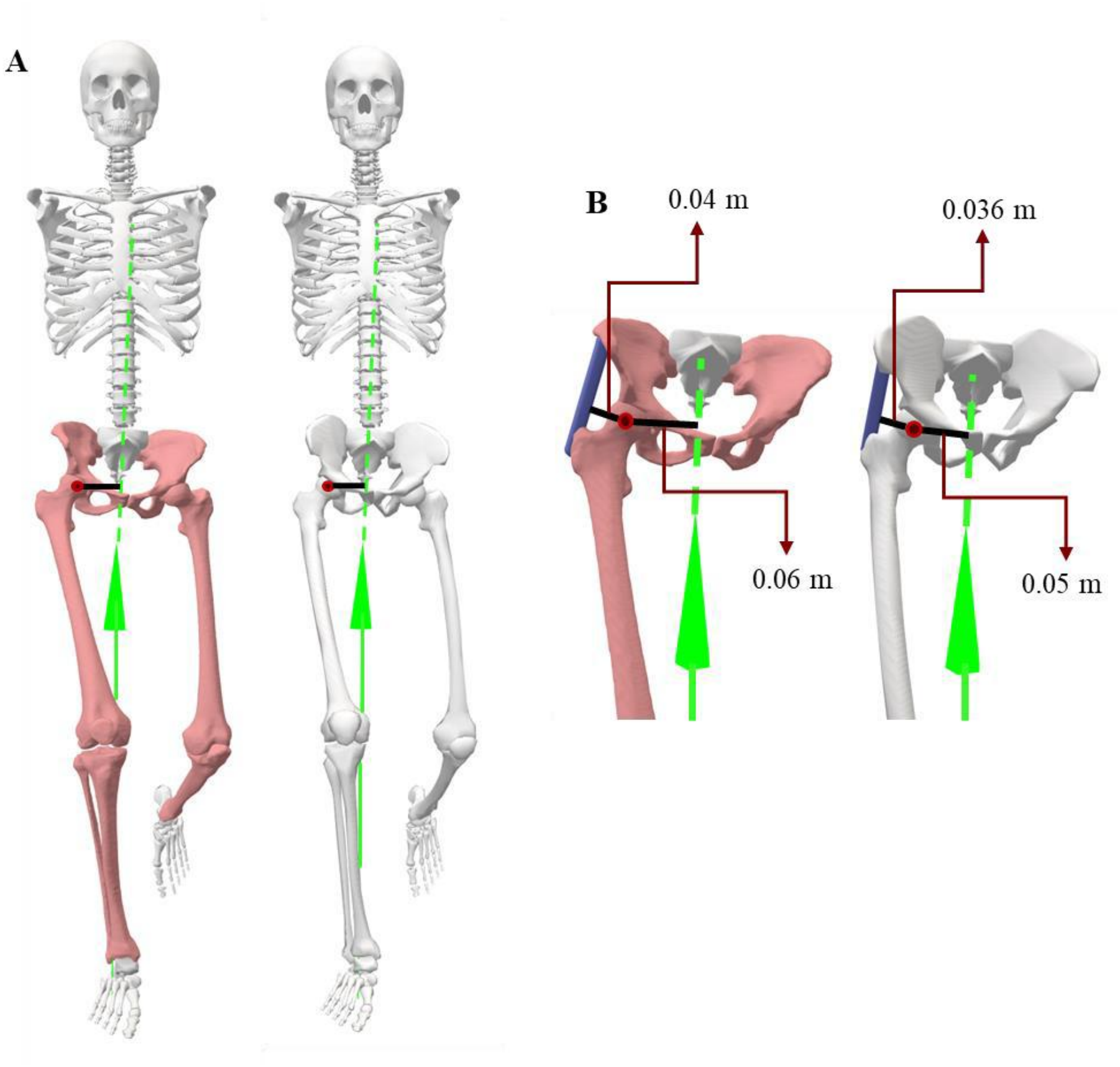
Sex-specific musculoskeletal models. The resultant ground reaction force (green arrow) and corresponding moment arm (black line) are depicted in the female-specific (left) and male-specific (right) musculoskeletal models (A). A zoomed-in view of the female-specific (left) and male-specific (right) models illustrates the moment arms of the right gluteus medius muscle (black line to the left of the right hip joint center) and the resultant ground reaction force (black line to the right of the right hip joint center). The wider hip joint centers and flared-shaped ilia in the female-specific model result in greater moment arms for both the gluteus medius muscle and the ground reaction force compared to the male-specific model.

Many of the kinematic variables exhibited close correspondence between the female- and male-specific models. However, noticeable differences were observed for the hip rotation and subtalar joint angles (Figure 1), which can be attributed to anatomical variations in the models. For the female-specific model, there were differences in the long axis orientation of the proximal femur and distal tibia and fibula bone geometries relative to the male-specific model, which underlie the hip rotation and subtalar joint angle differences. Because these models, as with all current generic musculoskeletal models, are based on individual female and male specimens, it is unclear if these represent consistent sex differences or are idiosyncratic to these two individuals. This issue could be addressed in the future by the development of generic models that are based on morphologies averaged across multiple individuals.

Subject-specific models based on MRI data^3^ or models from an anatomical database^37,38^ that closely match the anthropometry of a specific subject will always provide more accurate representation of musculoskeletal geometry than a scaled generic model. However, the time and effort required to create highly parameterized subject-specific models is often infeasible and the necessary imaging equipment may not be available. When a generic model is used with female subjects, the female-specific model described in the present study provides a direct representation of female pelvis and lower limb anatomy and should be superior to using generic models based on male anatomical data. In this project, we evaluated non-uniform scaling of the male pelvis to assess whether that would better capture the salient anatomical features in female subjects. However, we found little difference in gait variables between the uniform and non-uniform scaling approaches, suggesting that non-uniform scaling of a male model is insufficient to capture the effects of female anatomy on gait biomechanics. This finding underscores the importance of incorporating a sex-specific pelvis when studying sex differences in gait. Our non-uniform scaling approach differed from previous studies,^40,42^ which combined non-uniform scaling with subject-specific hip joint centers derived from MRI and CT data, respectively. However, those approaches did produce differences when compared to uniformly scaled models.^40,42^ In cases where subject-specific MRI or CT data are not available, the female-specific model used in the present study provides a valuable alternative that should better account for sex-specific pelvis morphology in gait analysis.

One of the potential limitations of this study is that, although several gait variables differed in magnitude between the female- and male-specific models, there was no gold standard for comparison, such as directly measured hip contact forces. Nevertheless, since the pelvis and lower limb bone geometries in the female-specific model are based on female anatomy, the results for the female-specific model are expected to more accurately reflect the true values. When compared with published data, the population average scaled sex-specific models generally reproduced female–male results for muscle moment arms and peak isometric joint moments. Agreement was particularly close for the gluteus medius^63^ and gluteus maximus^62^ moment arms, whereas correspondence in magnitude was weaker for the hamstrings and adductor magnus moment arms.^62^ The population average scaled models also produced similar normalized peak isometric joint moments for most lower limb joint motions, consistent with examples from the literature.^64,65^ For both muscle moment arms and peak isometric joint moments, the population average scaled model were not matched to the subjects in the referenced experimental data sources, so exact matches in magnitudes were not expected. Nevertheless, the general agreement with sex-specific trends reported in the literature supports the suitability of the sex-specific models for the comparative analyses performed in this study. Another limitation is that, since the female-specific model includes male foot bone geometries, sex differences in foot biomechanics will not be accounted for. While the present female-specific model fills an important gap, there is a need to further develop female musculoskeletal models.

The present female-specific musculoskeletal model is particularly useful when research focuses on outcomes sensitive to anatomical differences—such as 3-D hip joint kinematics, moments, or muscle forces, where sex-specific features may meaningfully influence results. In contrast, for outcomes less affected by underlying morphology, such as sagittal plane joint kinematics, knee or ankle variables, or when it is desirable to hold many model parameters constant across subjects, a model without sex-specific anatomical detail may be sufficient or desirable. Ultimately, the decision to use sex-specific models or the degree of anatomical customization should be guided by the sensitivity of the target outcomes to morphological variation.

In conclusion, many of the gait variables differed in magnitude for females between the female- and male-specific models. These findings illustrate how using generic models based on male anatomical data with female subjects likely leads to incorrect estimates of important gait variables such as hip joint contact forces. This study underscores the importance of incorporating sex-specific musculoskeletal geometry to better understand sex differences in human gait and highlights the need to develop a comprehensive full-body female musculoskeletal model.

## ACKNOWLEDGEMENTS

We thank Dr. Lindsey Lepley and Dr. Talia Moore for their helpful contributions to this study.

