## Supporting Information for "Sensitivity of Gait Variables to Sex-Specific Pelvis and Lower Limb Geometries in Musculoskeletal Models"

This Supporting Information reports cross-correlation coefficients and root mean squared deviations for individual kinematic, joint moment, and hip muscle force variables across the model and scaling conditions. Mean and standard deviation waveforms for kinematic, joint-moment, and hip muscle force variables are also presented for the four conditions (UF: uniform scaling female-specific model, NUF: non-uniform scaling female-specific model, UM: uniform scaling male-specific model, and NUM: non-uniform scaling male-specific model). Lastly, muscle moment arms and peak isometric joint moments are compared with literature data.

### S1 Cross-correlation coefficients and root mean squared deviations for gait variables

The following three tables include cross-correlation coefficients and root mean squared deviations for kinematics (Table S1), joint moments (Table S2) and hip muscle forces (Table S3) for all comparisons.

Table S1 Mean cross-correlation coefficients (r) and root mean squared deviations (rmsd) for individual kinematic variables across the model (female- and male-specific) and scaling (uniform and non-uniform) conditions. The conditions were UF: uniform scaling female-specific model, NUF: non-uniform scaling female-specific model, UM: uniform scaling male-specific model, and NUM: non-uniform scaling male-specific model.

| | **Cross-correlation coefficient & rmsd values for kinematic variables** | | | | | | | | |
|---|---|---|---|---|---|---|---|---|---|
| Conditions | Pelvic Rotation | Pelvic List | Pelvic Tilt | Hip Flex-Ext | Hip Abd-Add | Hip Rotation | Knee Angle | Ankle Angle | Subtalar Angle |
| UF vs UM | 0.999<br>0.17 | 0.991<br>0.75 | 0.994<br>0.20 | 1.000<br>0.46 | 0.984<br>1.39 | 0.640<br>3.66 | 1.000<br>1.27 | 0.952<br>3.50 | 0.942<br>4.03 |
| NUF vs NUM | 1.000<br>0.16 | 0.994<br>0.68 | 0.997<br>0.17 | 1.000<br>0.43 | 0.987<br>1.34 | 0.881<br>2.60 | 1.000<br>1.16 | 0.976<br>2.05 | 0.966<br>3.14 |
| Female vs Male | 1.000<br>0.15 | 0.992<br>0.71 | 0.996<br>0.18 | 1.000<br>0.44 | 0.986<br>1.36 | 0.781<br>3.13 | 1.000<br>1.21 | 0.963<br>2.77 | 0.955<br>3.59 |
| UF vs NUF | 0.997<br>0.28 | 0.983<br>0.80 | 0.983<br>0.53 | 1.000<br>0.46 | 0.987<br>1.06 | 0.897<br>1.39 | 1.000<br>0.68 | 0.966<br>3.01 | 0.997<br>0.68 |
| UM vs NUM | 0.998<br>0.24 | 0.989<br>0.71 | 0.989<br>0.50 | 1.000<br>0.40 | 0.992<br>0.93 | 0.996<br>0.45 | 1.000<br>0.71 | 0.986<br>1.54 | 0.999<br>0.41 |
| Uniform vs Non-uniform | 0.998<br>0.25 | 0.987<br>0.76 | 0.986<br>0.51 | 1.000<br>0.43 | 0.990<br>1.00 | 0.978<br>0.88 | 1.000<br>0.69 | 0.975<br>2.28 | 0.999<br>0.33 |

The first value in each cell represents the cross-correlation coefficient, and the second value represents the rmsd in degrees. All lower limb variables are reported for the right side.

Table S2 Mean cross-correlation coefficients (r) and root mean squared deviations (rmsd) for individual joint moment variables across the model (female- and male-specific) and scaling (uniform and non-uniform) conditions. The conditions were UF: uniform scaling female-specific model, NUF: non-uniform scaling female-specific model, UM: uniform scaling male-specific model, and NUM: non-uniform scaling male-specific model.

| | **Cross-correlation coefficient & rmsd values for joint moment variables** | | | | | |
| --- | --- | --- | --- | --- | --- | --- |
| Conditions | Hip Flex-Ext | Hip Abd-Add | Hip Rotation | Knee | Ankle | Subtalar |
| UF vs UM | 0.999<br>0.14 | 0.999<br>1.09 | 0.997<br>0.15 | 0.998<br>0.36 | 0.999<br>0.48 | 0.977<br>0.56 |
| NUF vs NUM | 0.999<br>0.20 | 0.998<br>1.08 | 0.997<br>0.14 | 0.999<br>0.23 | 0.999<br>0.46 | 0.961<br>0.65 |
| Female vs Male | 0.999<br>0.17 | 0.998<br>1.08 | 0.997<br>0.14 | 0.999<br>0.29 | 0.999<br>0.47 | 0.970<br>0.61 |
| UF vs NUF | 0.998<br>0.27 | 1.000<br>0.37 | 0.999<br>0.07 | 0.999<br>0.25 | 1.000<br>0.15 | 0.999<br>0.08 |
| UM vs NUM | 0.999<br>0.21 | 1.000<br>0.36 | 0.999<br>0.06 | 1.000<br>0.11 | 1.000<br>0.12 | 0.999<br>0.11 |
| Uniform vs Non-uniform | 0.998<br>0.24 | 1.000<br>0.36 | 0.999<br>0.06 | 0.999<br>0.18 | 1.000<br>0.14 | 1.000<br>0.09 |

The first value in each cell represents the cross-correlation coefficient, and the second value represents the rmsd in %BWxLL. All variables are reported for the right side.

Table S3 Mean cross-correlation coefficients (r) and root mean squared deviations (rmsd) for individual hip muscle force variables across the model (female- and male-specific) and scaling (uniform and non-uniform) conditions. The conditions were UF: uniform scaling female-specific model, NUF: non-uniform scaling female-specific model, UM: uniform scaling male-specific model, and NUM: non-uniform scaling male-specific model.

| | **Cross-correlation coefficient & rmsd values for muscle force variables** | | | | | |
| --- | --- | --- | --- | --- | --- | --- |
| Conditions | Hip Ext Rot | Hip Int Rot | Hip Extensors | Hip Flexors | Hip Abductors | Hip Adductors |
| UF vs UM | 0.973<br>67.0 | 0.990<br>120.4 | 0.983<br>57.5 | 0.998<br>191.3 | 0.980<br>69.8 | 0.924<br>11.9 |
| NUF vs NUM | 0.971<br>63.4 | 0.995<br>127.2 | 0.980<br>60.1 | 0.998<br>161.7 | 0.984<br>70.3 | 0.944<br>11.8 |
| Female vs Male | 0.973<br>64.7 | 0.993<br>123.4 | 0.982<br>58.6 | 0.998<br>176.0 | 0.982<br>69.7 | 0.935<br>11.8 |
| UF vs NUF | 0.995<br>20.8 | 0.999<br>32.4 | 0.998<br>15.2 | 0.998<br>76.5 | 0.999<br>19.5 | 0.998<br>1.1 |
| UM vs NUM | 0.998<br>20.2 | 0.999<br>17.9 | 0.999<br>13.8 | 0.999<br>42.0 | 0.998<br>22.8 | 0.996<br>2.4 |
| Uniform vs Non-uniform | 0.998<br>19.0 | 0.999<br>24.0 | 0.999<br>13.6 | 0.999<br>58.5 | 0.999<br>20.2 | 0.998<br>1.4 |

The first value in each cell represents the cross-correlation coefficient, and the second value represents the rmsd in Newtons. All variables are reported for the right side.

### S2 Mean and standard deviation for kinematic variables

Each of the following four figures (Figures S1-S4) present the mean and standard deviation of kinematic variables for each condition.

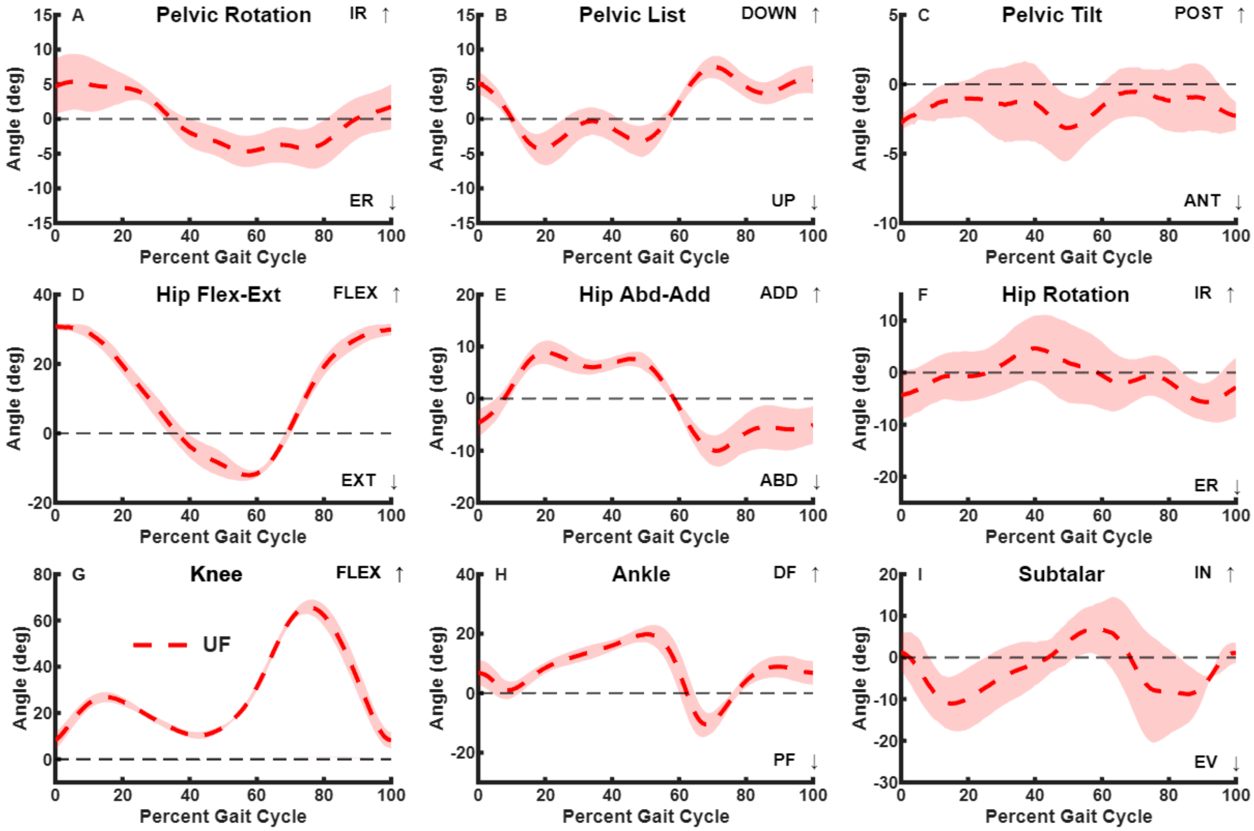


Figure S1 Mean (dashed line) and standard deviation (shaded region) of global pelvis angles (A-C) and joint angles for the hip (D-F), knee (G), and ankle complex (H-I) for the uniform scaling female-specific model (UF). IR: internal rotation, ER: external rotation, ANT: anterior, POST: posterior, FLEX: flexion, EXT: extension, ADD: adduction, ABD: abduction, DF: dorsiflexion, PF: plantar flexion, IN: inversion, and EV: eversion. All lower limb variables are reported for the right side.

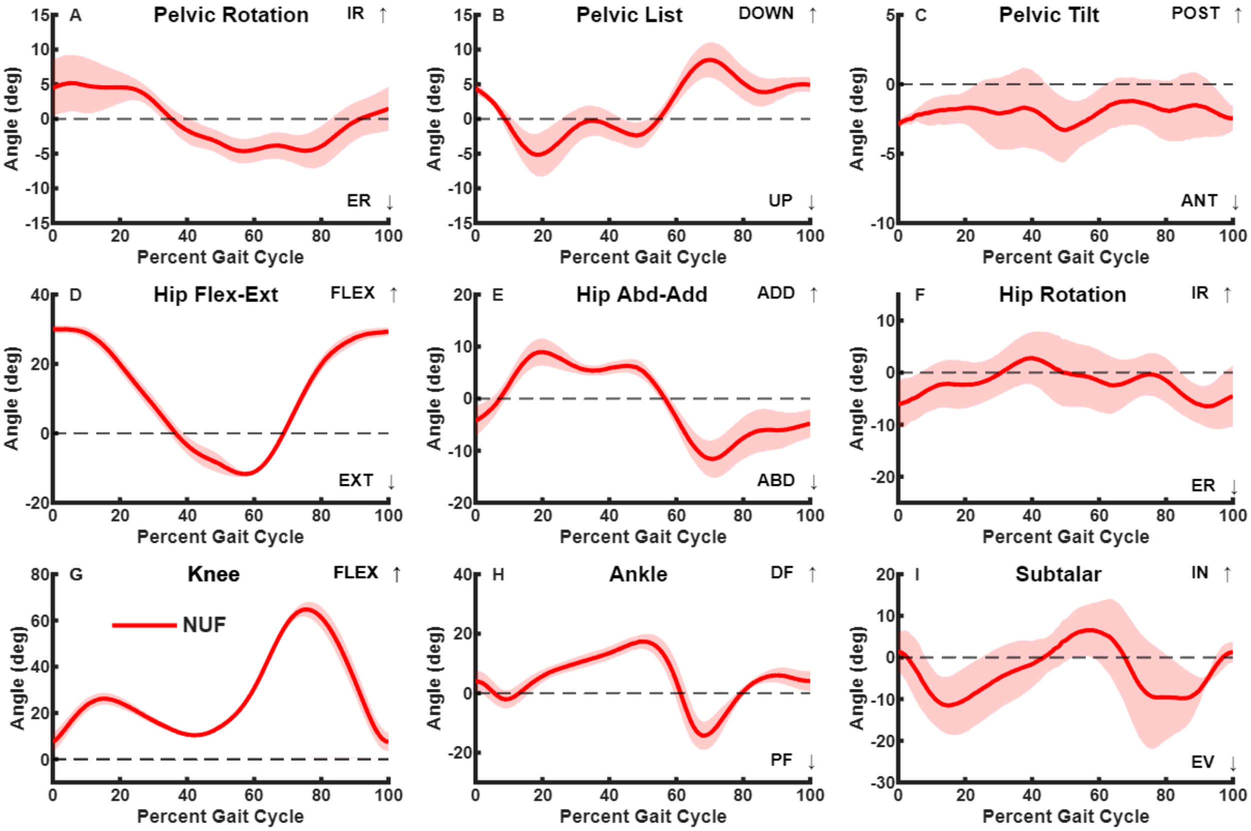


Figure S2 Mean (solid line) and standard deviation (shaded region) of global pelvis angles (A-C) and joint angles for the hip (D-F), knee (G), and ankle complex (H-I) for the non-uniform scaling female-specific model (NUF). IR: internal rotation, ER: external rotation, ANT: anterior, POST: posterior, FLEX: flexion, EXT: extension, ADD: adduction, ABD: abduction, DF: dorsiflexion, PF: plantar flexion, IN: inversion, and EV: eversion. All lower limb variables are reported for the right side.

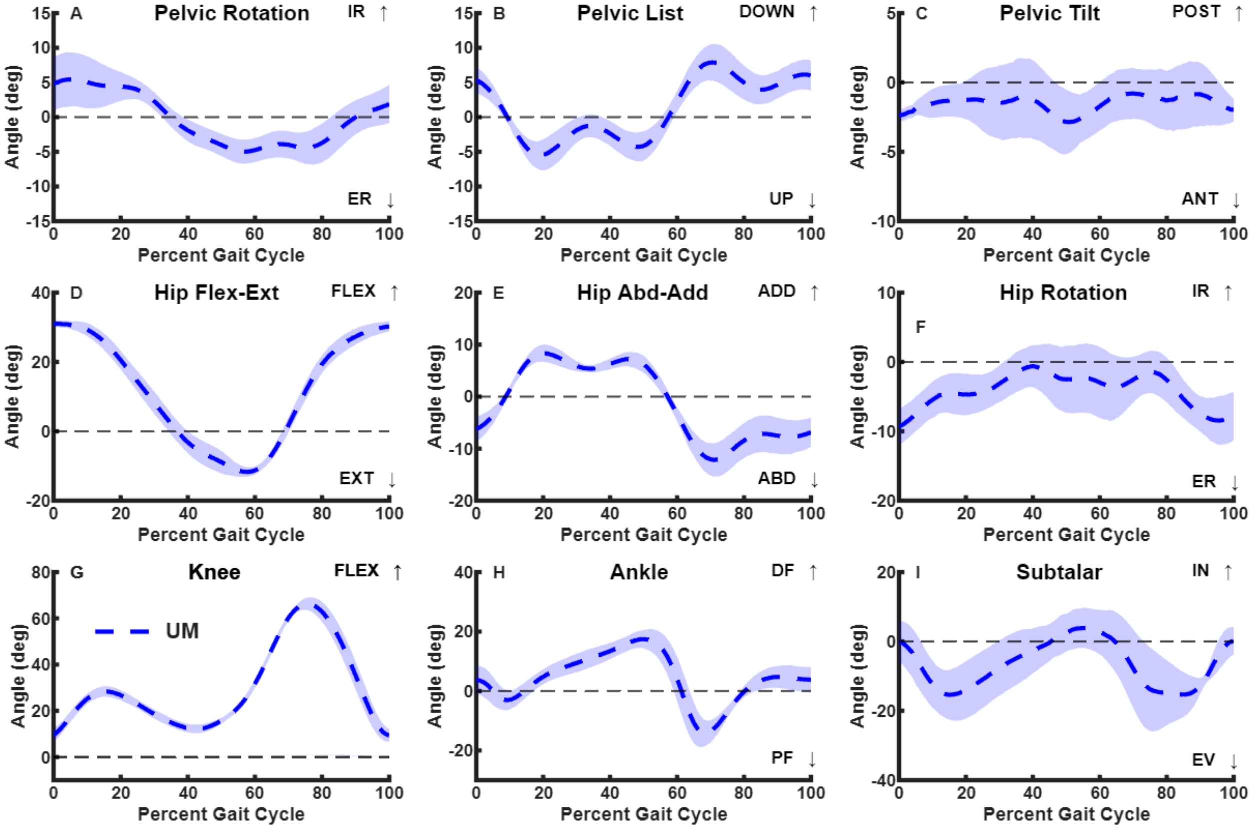


Figure S3 Mean (dashed line) and standard deviation (shaded region) of global pelvis angles (A-C) and joint angles for the hip (D-F), knee (G), and ankle complex (H-I) for the uniform scaling male-specific model (UM). IR: internal rotation, ER: external rotation, ANT: anterior, POST: posterior, FLEX: flexion, EXT: extension, ADD: adduction, ABD: abduction, DF: dorsiflexion, PF: plantar flexion, IN: inversion, and EV: eversion. All lower limb variables are reported for the right side.

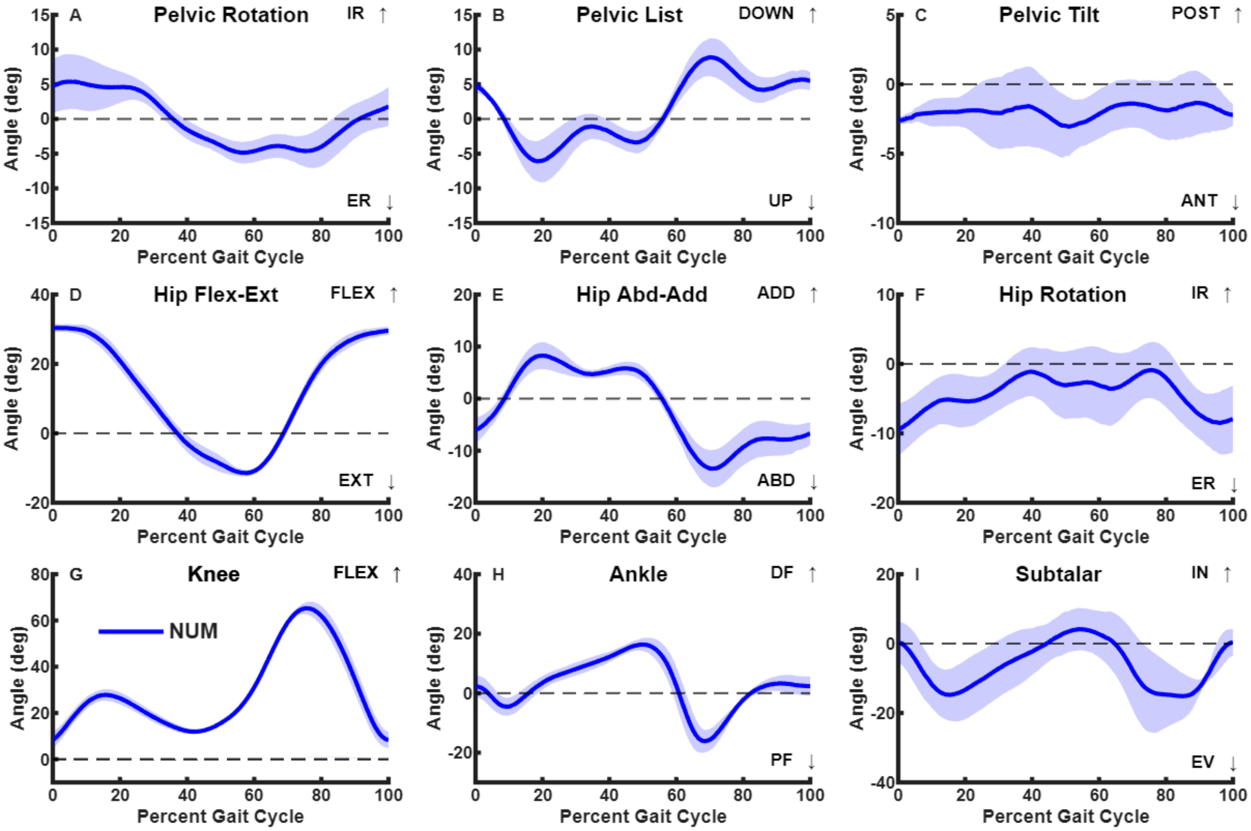


Figure S4 Mean (solid line) and standard deviation (shaded region) of global pelvis angles (A-C) and joint angles for the hip (D-F), knee (G), and ankle complex (H-I) for the non-uniform scaling male-specific model (NUM). IR: internal rotation, ER: external rotation, ANT: anterior, POST: posterior, FLEX: flexion, EXT: extension, ADD: adduction, ABD: abduction, DF: dorsiflexion, PF: plantar flexion, IN: inversion, and EV: eversion. All lower limb variables are reported for the right side.

### S3 Mean and standard deviation for joint moments

Each of the following four figures (Figures S5-S8) presents the mean and standard deviation of joint moments for each condition.

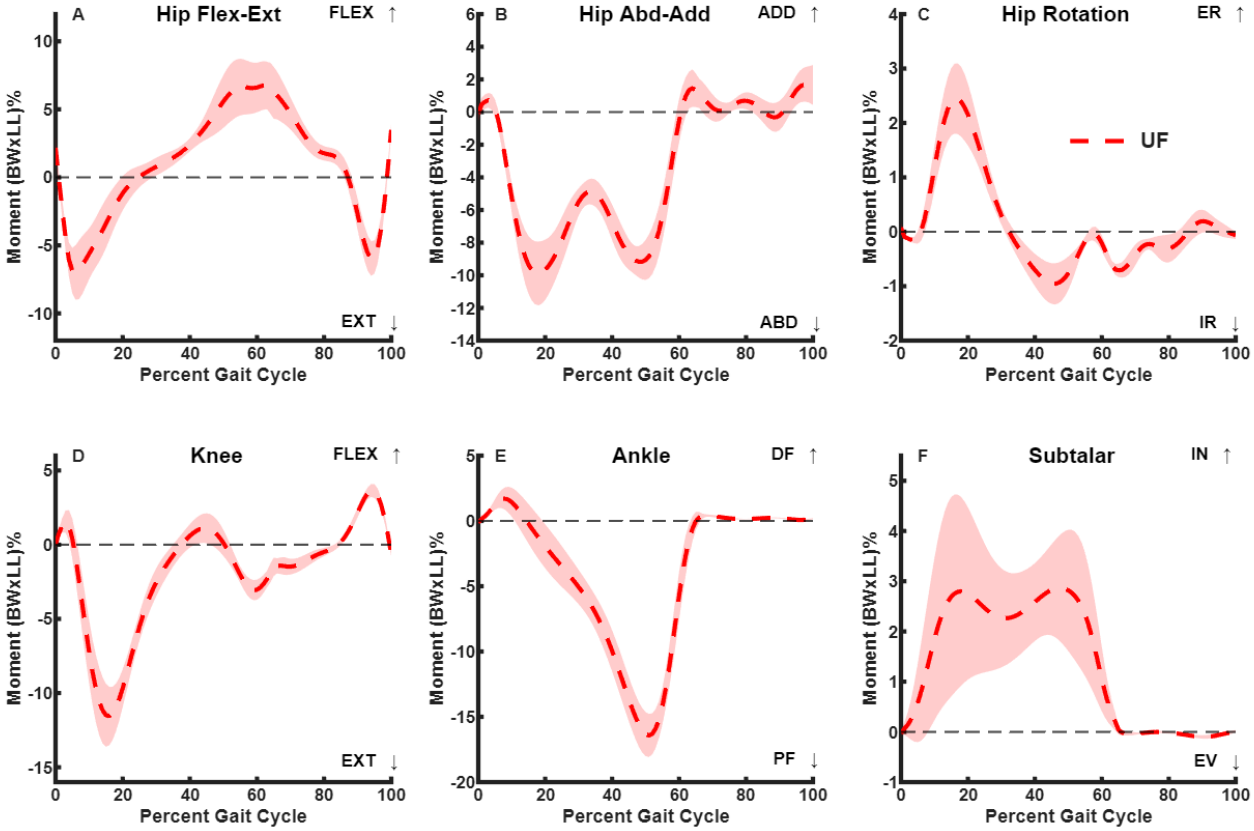


Figure S5 Mean (dashed line) and standard deviation (shaded region) of joint moments (normalized to body weight and limb length, expressed as a percentage) for the hip (A-C), knee (D), and ankle complex (E & F) for the uniform scaling female-specific model (UF). FLEX: flexion, EXT: extension, ADD: adduction, ABD: abduction, IR: internal rotation, ER: external rotation, DF: dorsiflexion, PF: plantar flexion, IN: inversion, and EV: eversion. All variables are reported for the right side.

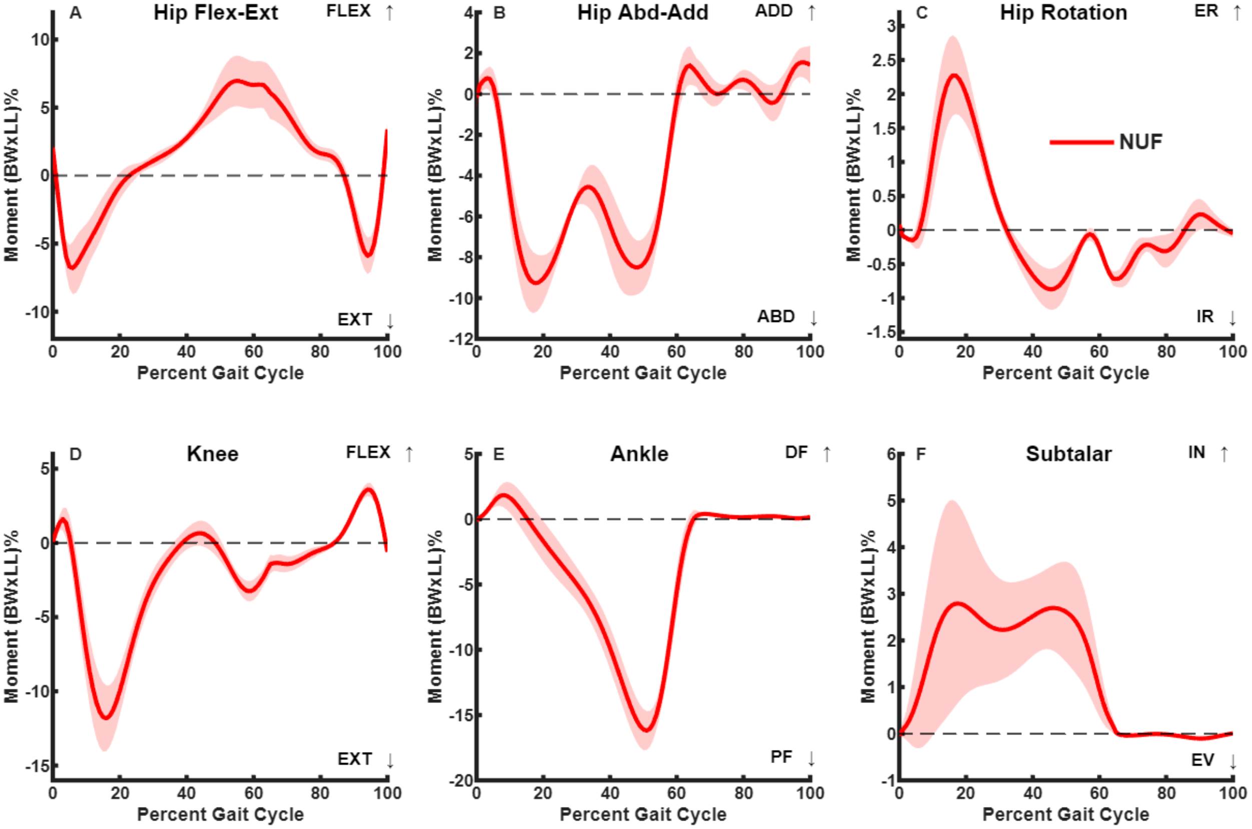


Figure S6 Mean (solid line) and standard deviation (shaded region) of joint moments (normalized to body weight and limb length, expressed as a percentage) for the hip (A-C), knee (D), and ankle complex (E & F) for the non-uniform scaling female-specific model (NUF). FLEX: flexion, EXT: extension, ADD: adduction, ABD: abduction, IR: internal rotation, ER: external rotation, DF: dorsiflexion, PF: plantar flexion, IN: inversion, and EV: eversion. All variables are reported for the right side.

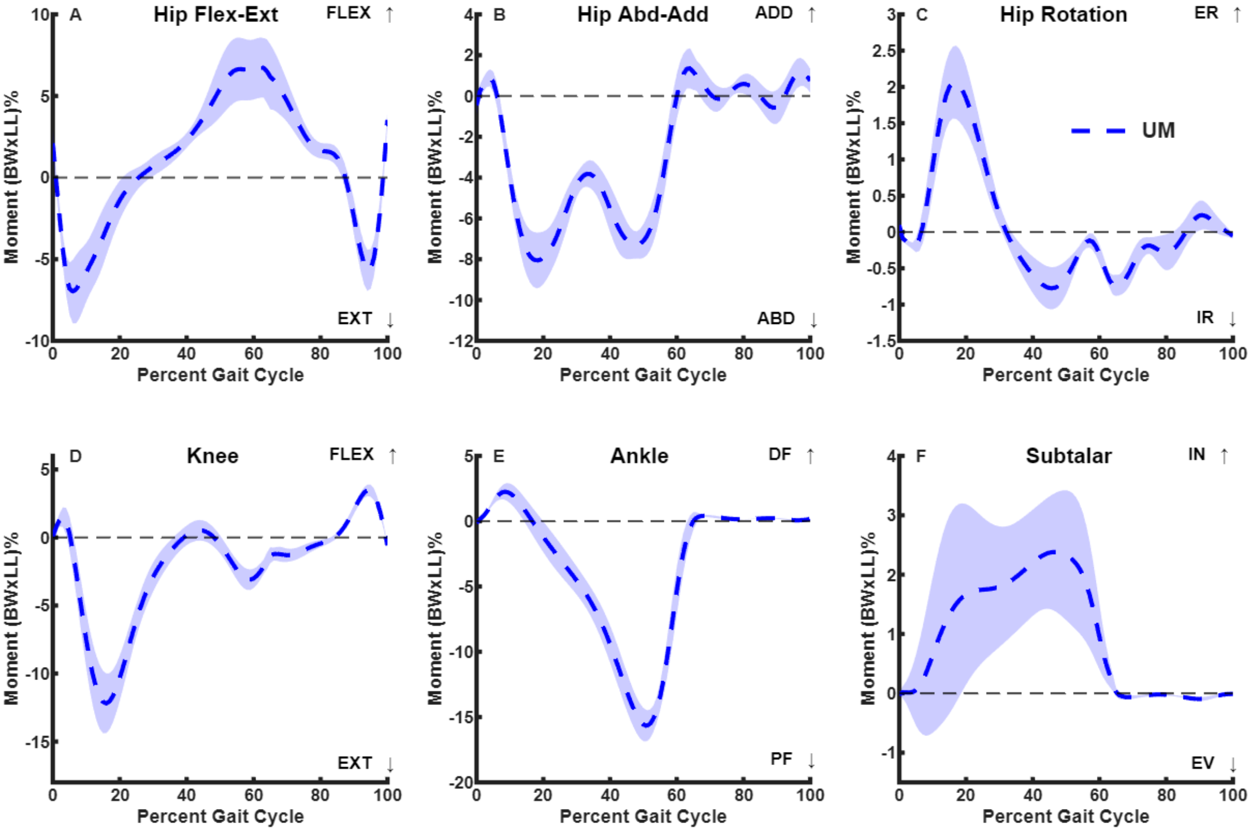


Figure S7 Mean (dashed line) and standard deviation (shaded region) of joint moments (normalized to body weight and limb length, expressed as a percentage) for the hip (A-C), knee (D), and ankle complex (E & F) for the uniform scaling male-specific model (UM). FLEX: flexion, EXT: extension, ADD: adduction, ABD: abduction, IR: internal rotation, ER: external rotation, DF: dorsiflexion, PF: plantar flexion, IN: inversion, and EV: eversion. All variables are reported for the right side.

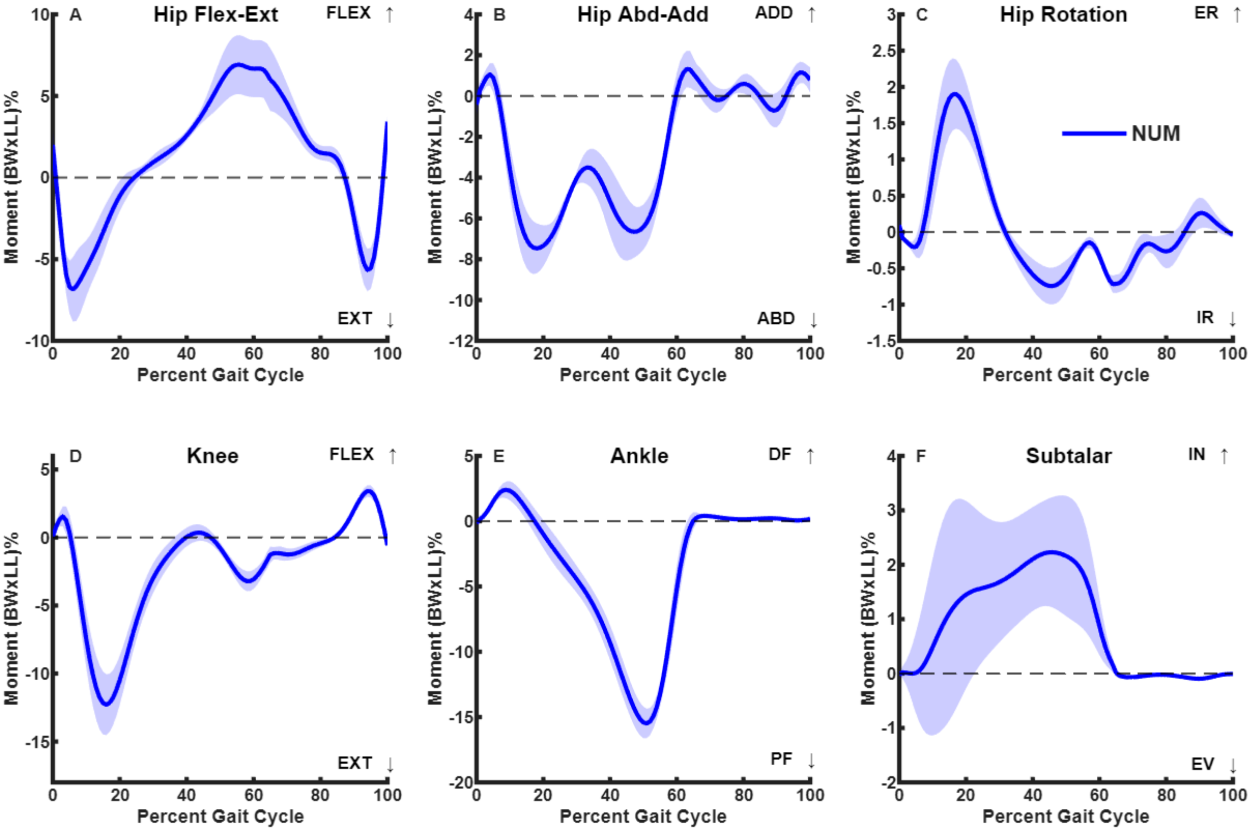


Figure S8 Mean (solid line) and standard deviation (shaded region) of joint moments (normalized to body weight and limb length, expressed as a percentage) for the hip (A-C), knee (D), and ankle complex (E & F) for the non-uniform scaling male-specific model (NUM). FLEX: flexion, EXT: extension, ADD: adduction, ABD: abduction, IR: internal rotation, ER: external rotation, DF: dorsiflexion, PF: plantar flexion, IN: inversion, and EV: eversion. All variables are reported for the right side.

### S4 Mean and standard deviation for hip muscle forces

Each of the following four figures (Figures S9-S12) presents the mean and standard deviation of hip muscle forces for each condition.

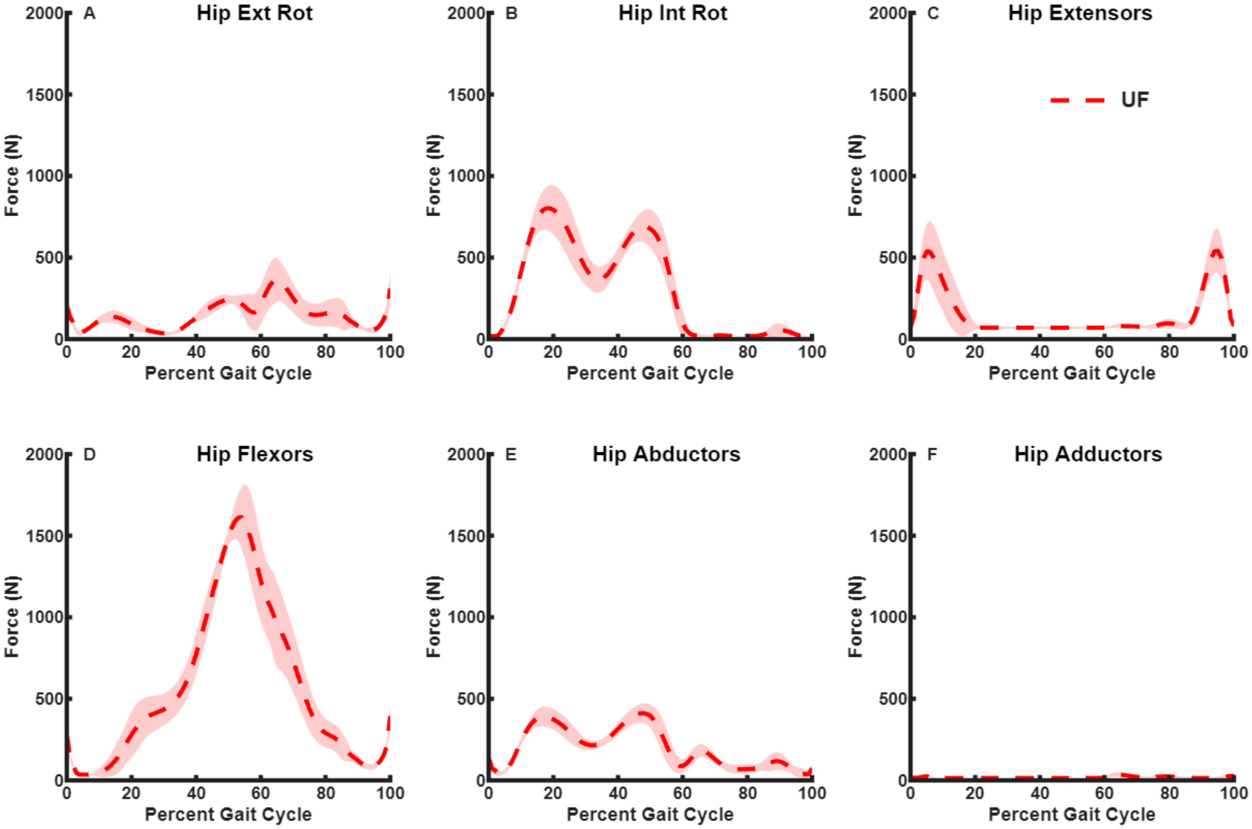


Figure S9 Mean (dashed line) and standard deviation (shaded region) of muscle forces for the hip external & internal rotators (A & B), extensors & flexors (C & D), and abductors & adductors (E & F) for the uniform scaling female-specific model (UF). All variables are reported for the right side.

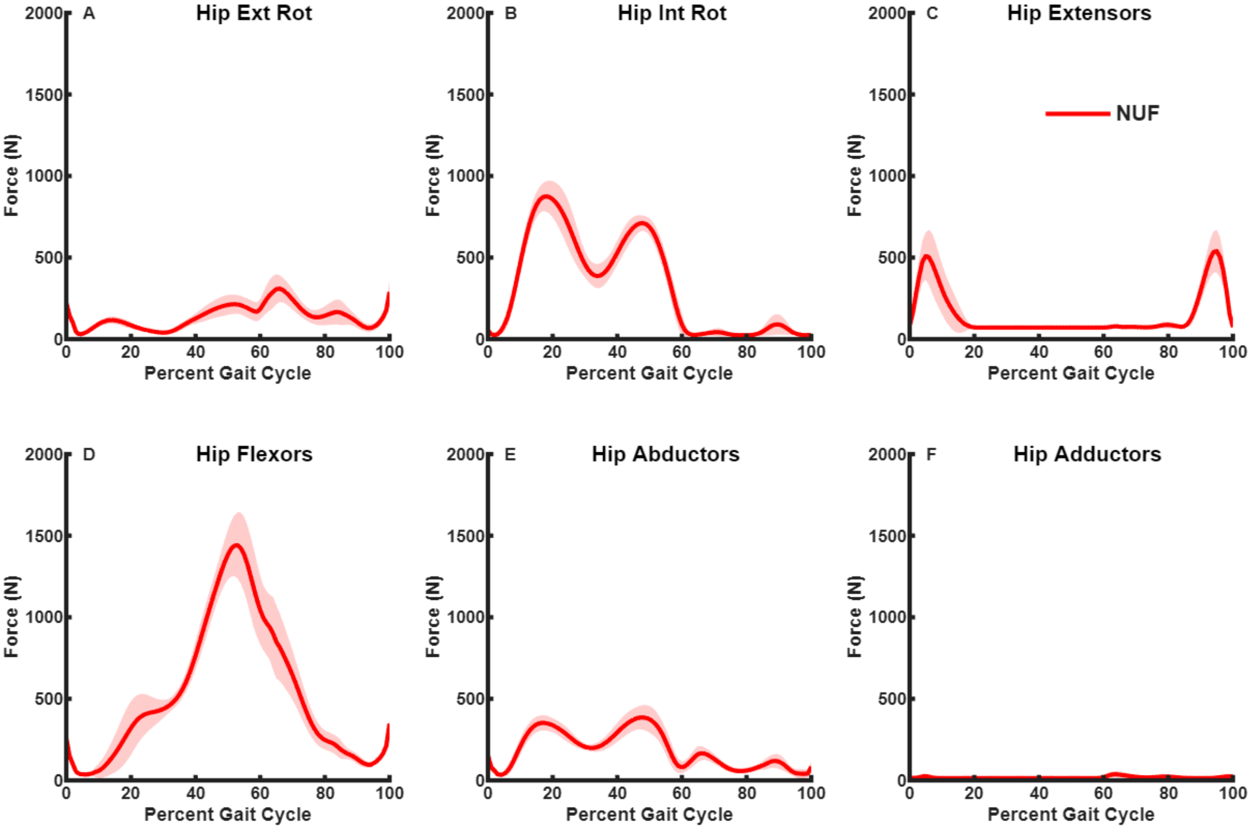


Figure S10 Mean (solid line) and standard deviation (shaded region) of muscle forces for the hip external & internal rotators (A & B), extensors & flexors (C & D), and abductors & adductors (E & F) for the non-uniform scaling female-specific model (NUF). All variables are reported for the right side.

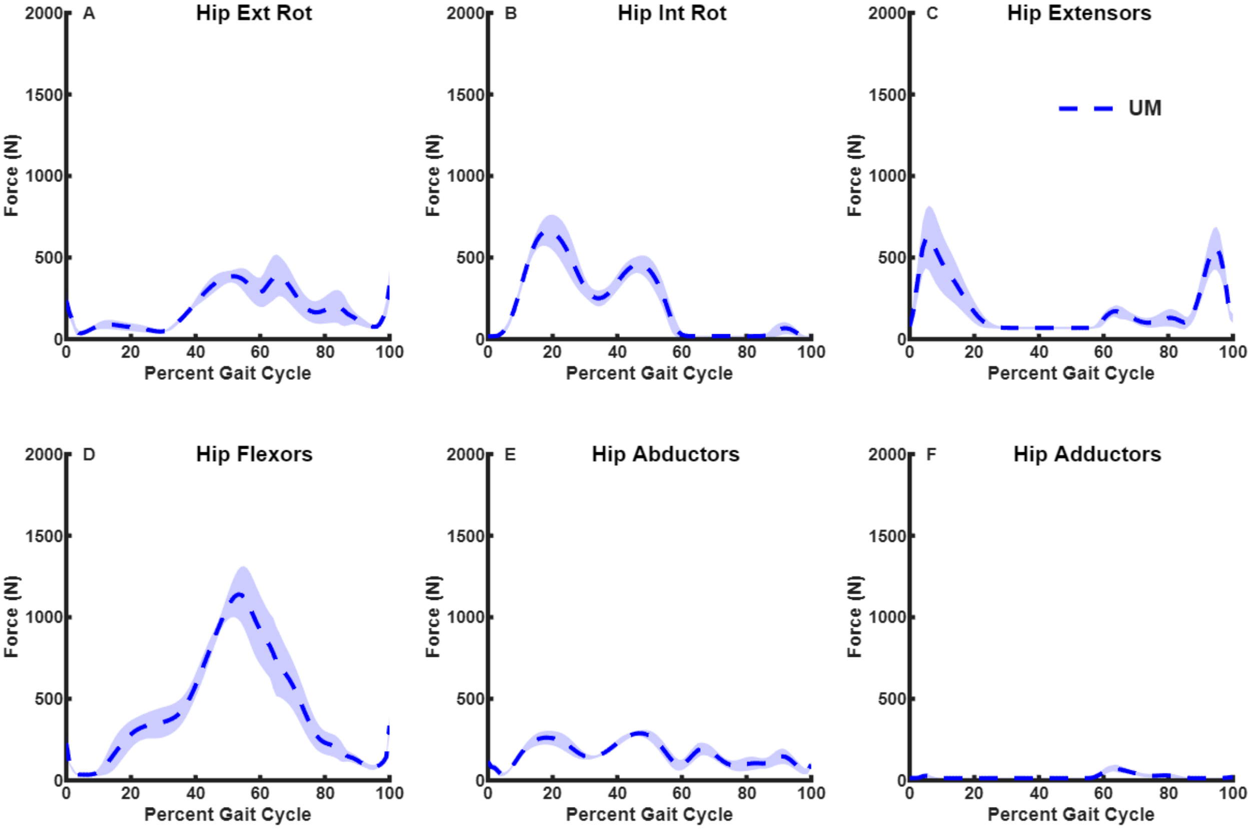


Figure S11 Mean (dashed line) and standard deviation (shaded region) of muscle forces for the hip external & internal rotators (A & B), extensors & flexors (C & D), and abductors & adductors (E & F) for the uniform scaling male-specific model (UM). All variables are reported for the right side.

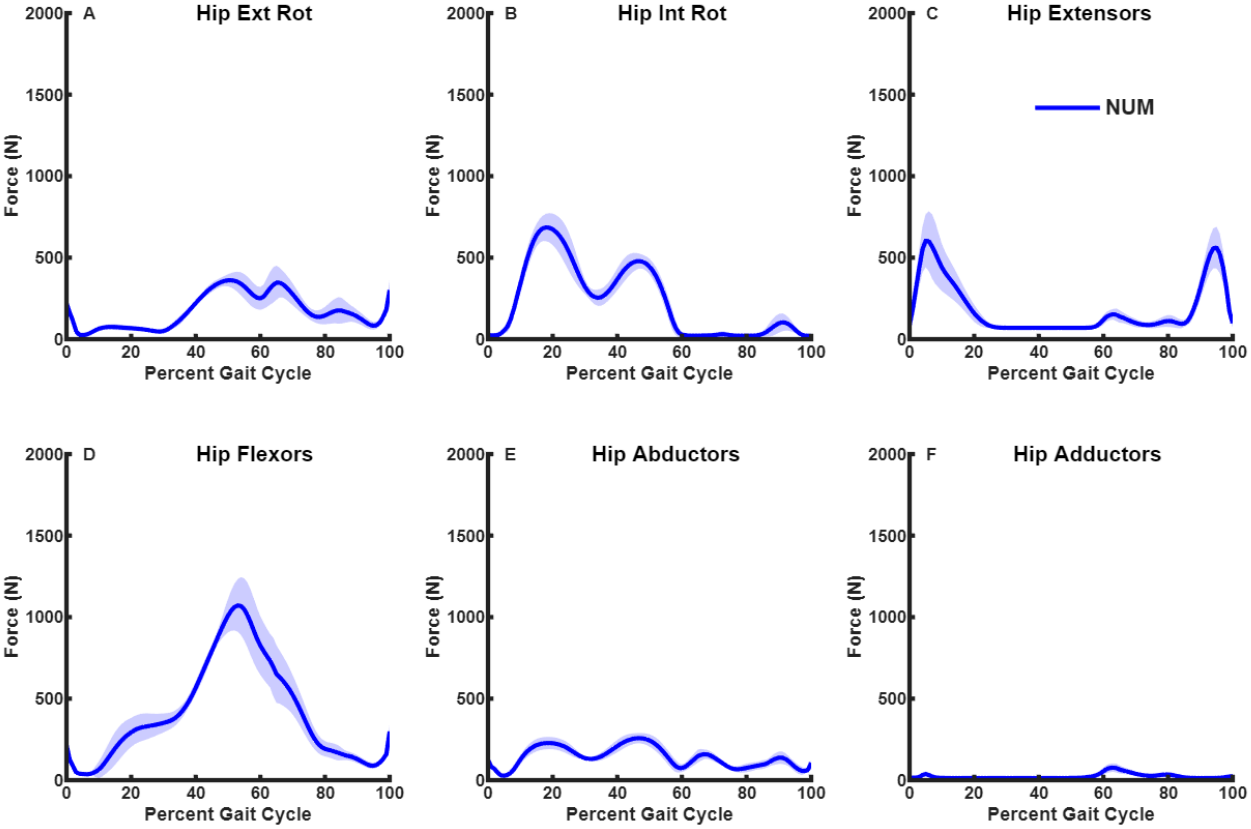


Figure S12 Mean (solid line) and standard deviation (shaded region) of muscle forces for the hip external & internal rotators (A & B), extensors & flexors (C & D), and abductors & adductors (E & F) for the non-uniform scaling male-specific model (NUM). All variables are reported for the right side.

### S5 Mean and standard deviation for hip joint contact force

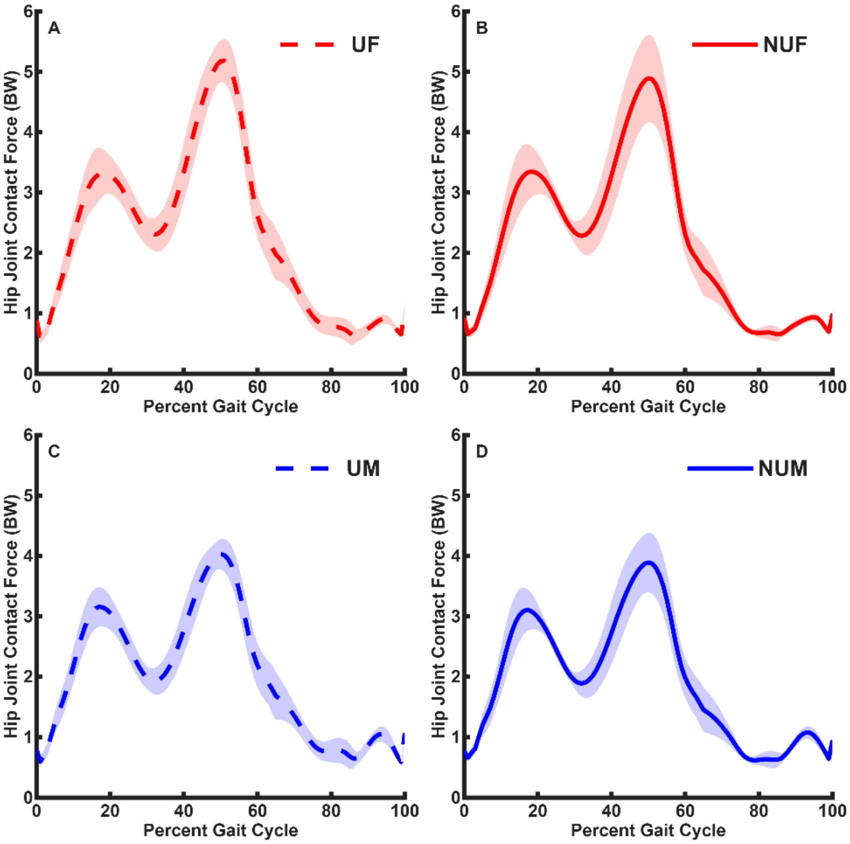


Figure S13 Mean (dashed line) and standard deviation (shaded region) of right hip joint contact force (normalized to body weight) for the uniform scaling female-specific model (UF; A), non-uniform scaling female-specific model (NUF; B), uniform scaling male-specific model (UM; C), and non-uniform scaling male-specific model (NUM; D)

### S6 Muscle moment arms and peak isometric joint moments

The following text explains the muscle moment arm and peak isometric joint moment comparisons with literature data. To facilitate these comparisons, the female- and male-specific models were non-uniformly scaled to representative sex-specific adult heights[1] and a common absolute pelvis width of 17.5 cm, defined as the distance between the hip joint centers. The common absolute pelvis width specified for the population average scaled models was based on published data indicating comparable values in adult females and males.[2–5] Body masses of 75 kg for the male-specific model and 65 kg for the female-specific model were selected to approximate the global mean adult body mass indices.[6] Using these sex-specific average adult heights and body masses, muscle volumes were estimated using regression equations derived from imaging data,[7] and the maximum isometric force of each muscle was updated accordingly. Thus, we expect these two models should be representative of average adult females and males.

Few studies have reported hip muscle moment arms separately for females and males. Woyski et al.[8] reported sex-specific distances from the hip joint center to two landmarks on the greater trochanter that are closely related to the gluteus medius abduction moment arm. On average, these distances were 11% smaller in females than in males.[8] For comparison, the hip abduction moment arms of the three gluteus medius portions in the population average scaled models were calculated with the hip in the neutral position. When averaged across the three portions, the gluteus medius moment arm was 12% smaller in the population average scaled female-specific model than in the scaled male-specific model (Figure S14), showing close correspondence with the difference reported by Woyski et al.[8] Németh and Ohlsén[9] reported a single representative hip extension moment arm for each of the gluteus maximus, hamstrings, and adductor magnus muscles across a range of hip flexion angles. In the population average scaled models, the corresponding muscles were represented by multiple paths. At each hip flexion angle, moment arms in the population average sex-specific models were averaged across the three gluteus maximus portions, the three hamstring muscles (semimembranosus, semitendinosus, and biceps femoris long head), and the four adductor magnus portions. This produced one representative curve for each muscle or muscle group. These curves were evaluated across a comparable range of hip flexion angles, with all other joint coordinates maintained in their neutral positions. The gluteus maximus and hamstring moment arms were, on average, 9% and 3% smaller, respectively, in the population average scaled female-specific model than in the scaled male-specific model (Figure S14), whereas Németh and Ohlsén[9] reported corresponding differences of approximately 7% and 13%, respectively. Thus, the population average scaled models closely reproduced the difference reported for the gluteus maximus but showed a smaller female–male difference for the hamstrings. The moment arms of the four adductor magnus portions in the population average sex-specific models were averaged for comparison with the data reported by Németh and Ohlsén.[9] The resulting adductor magnus moment arm was, on average, 21% larger in the population average scaled female-specific model than in the scaled male-specific model (Fig. S14). Similarly, Németh and Ohlsén[9] reported that the adductor magnus moment arm was, on average, 23% larger in females across 0°–65° of hip flexion (i.e., from full extension to moderately flexed). However, the female–male difference decreased progressively with increasing hip flexion, reached zero at 65°, and reversed direction at greater flexion angles. Thus, the population average scaled sex-specific models reproduced the experimentally observed larger adductor magnus moment arm in females than in males at low and moderate hip flexion angles but did not reproduce the reversal in the female–male difference beyond 65° of hip flexion.

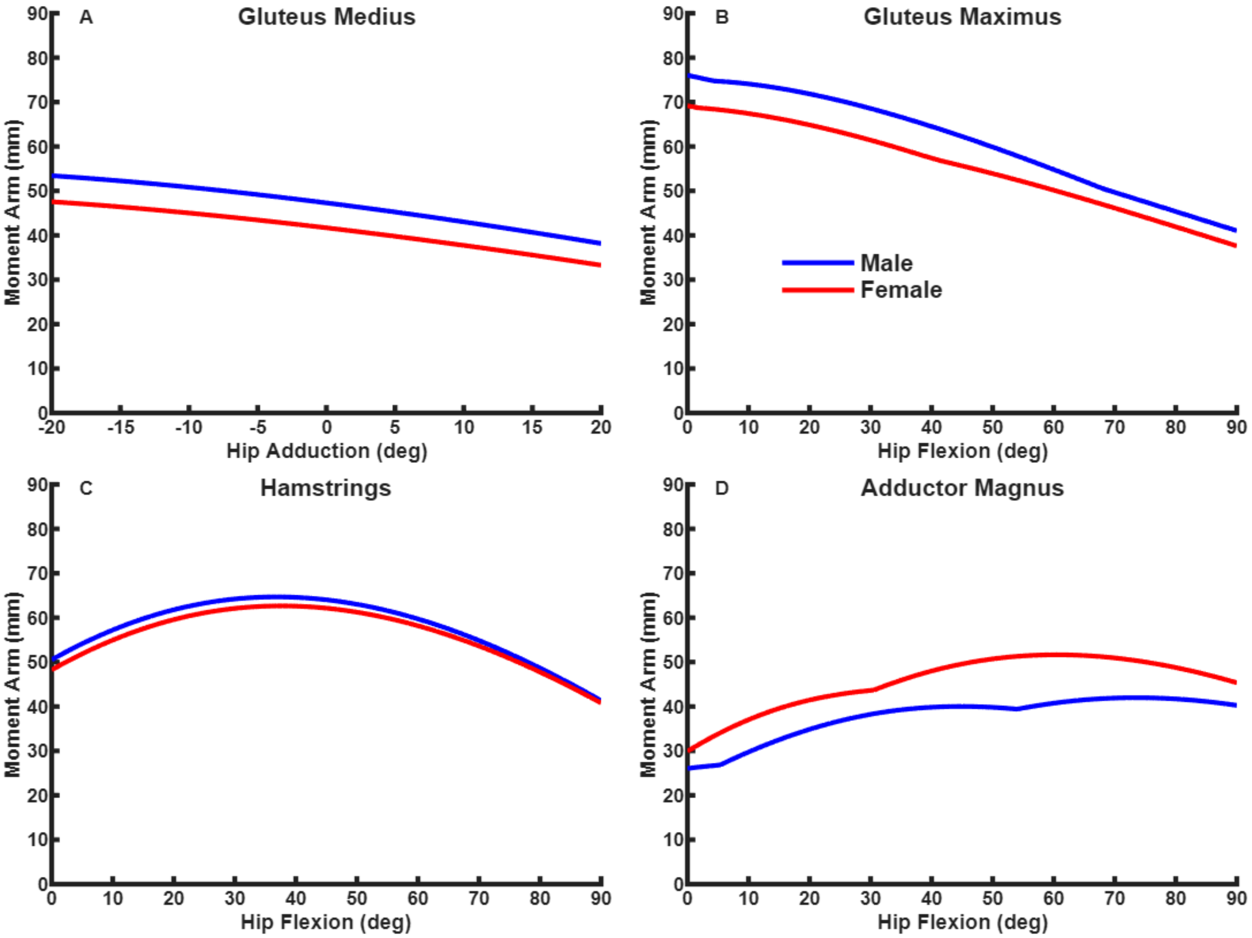


Figure S14 Mean muscle moment arm magnitudes for the non-uniformly scaled female-specific (red) and male-specific (blue) models. The gluteus medius hip abduction moment arm is shown across hip adduction–abduction angles (A), and the hip extension moment arms of the gluteus maximus (B), hamstrings (C), and adductor magnus (D) are shown across hip flexion angles. Negative hip adduction angles in panel A represent hip abduction.

Peak isometric joint moments were evaluated across the joint range of motion for hip flexion and extension, hip abduction and adduction, hip internal and external rotation, knee flexion and extension, ankle dorsiflexion and plantar flexion, and subtalar inversion and eversion (Figure S15). The population average scaled male model was stronger than the population average scaled female model in an absolute sense. However, with peak isometric hip, knee, ankle, and subtalar joint moments normalized to body weight and height, the strength was generally similar between models (Figure S15), which is a common finding in the experimental literature (summarized in[10] and[11]). The two exceptions were hip extension and hip adduction, where normalized strength was greater in the female model (Figure S15). Most hip adductor muscles also produce hip extension moments, so the similar results in peak isometric moments for hip extension and adduction may be related. Modeling muscle paths around the hip is challenging due to the large number of muscles and substantial range of motion; thus, this may represent an area for future improvements to both the female and male models. Another consideration is the muscle volume estimates. The maximum isometric muscle forces in the scaled models were estimated based on height and body mass using prediction equations derived from imaging data.[7] Thus, the present results are based on one plausible set of muscle strength parameters across the population average female and male models, which may differ from the characteristics of subjects in experimental studies to which the results are compared. Users interested in representing a particular individual or population can likewise scale the muscle peak isometric forces by muscle volume, dynamometry, or other data sources.

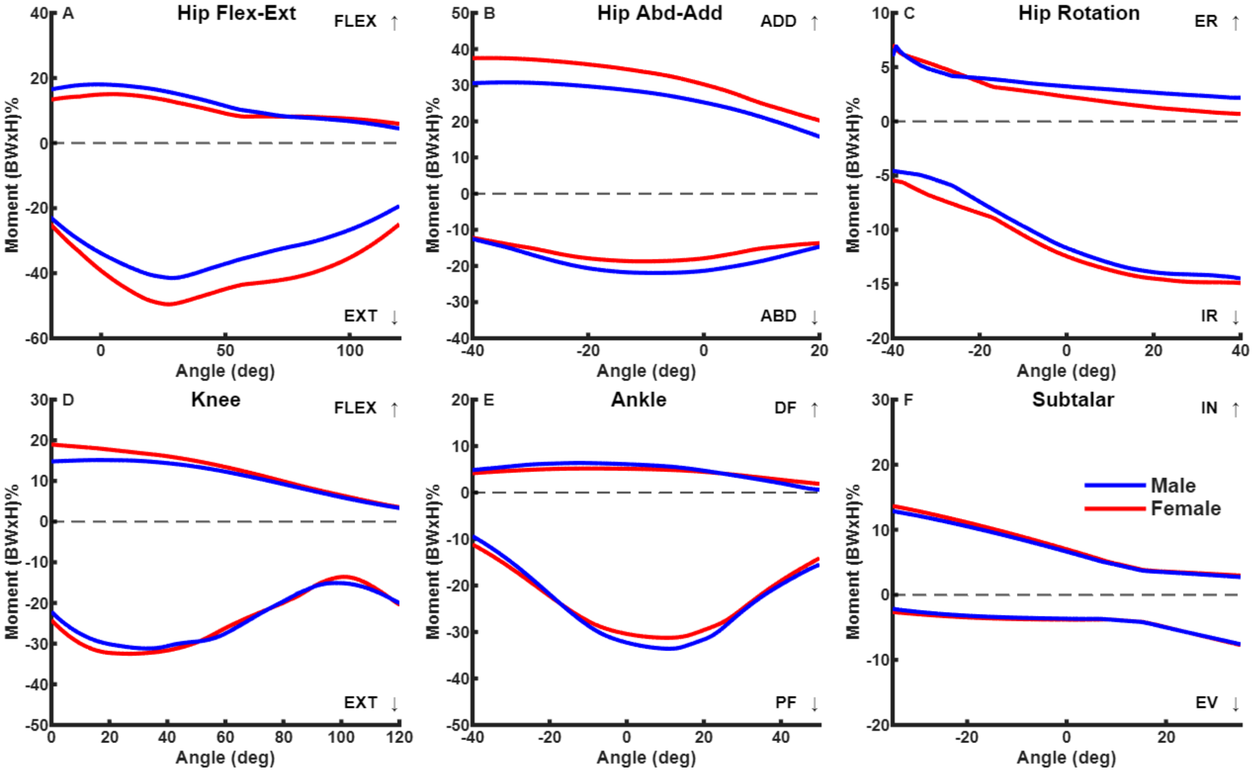


Figure S15 Peak isometric joint moments (normalized to body mass and height, and expressed as a percentage) for hip flexion–extension (A), hip abduction–adduction (B), hip internal–external rotation (C), knee flexion–extension (D), ankle dorsiflexion–plantar flexion (E), and subtalar inversion–eversion (F). Joint moments were normalized by body mass and height, across the joint ranges of motion for the non-uniformly scaled female-specific (red) and male-specific (blue) models. FLEX: flexion; EXT: extension; ADD: adduction; ABD: abduction; IR: internal rotation; ER: external rotation; DF: dorsiflexion; PF: plantar flexion; IN: inversion; EV: eversion.
